# Three-dimensional single-molecule tracking in living cells with isotropic precision of 15 nm

**DOI:** 10.64898/2026.12.14.771029

**Authors:** Anna Gaugutz, Lukas Velas, Elena Georgiou, Julian Maloberti, Simon Moser, Alexander Jesacher, Marina Bishara, Johannes B. Huppa, Stefan Howorka, Gerhard J. Schütz

## Abstract

Biomolecular function in cells is linked to their three-dimensional motion, yet routine single-molecule tracking remains substantially less precise along the optical axis than in the imaging plane, obscuring how molecules move relative to membranes or nanoscale structures. Here we introduce 3D-ISOTRAC, a single-molecule tracking approach that achieves isotropic 3D localization precision of 15 nm in living cells. 3D-ISOTRAC decodes axial position from changes in point-spread-function (psf) shape under defocused imaging conditions, and, for fluorophores close to the coverslip, further exploits psf changes caused by supercritical-angle fluorescence. Using membrane-anchored DNA nanostructures as molecular rulers, we show that measured precision agrees with theoretical limits to resolve nanometer-scale axial distances. We use 3D-ISOTRAC to map T-cell receptor motion on resting and activated T-cells, uncovering diffusion on microvilli and at cell edges and distinguishing membrane-associated from endocytosed receptors within the immunological synapse. Because it can be easily implemented on any conventional single-molecule fluorescence microscope, 3D-ISOTRAC offers an accessible route to high-precision three-dimensional single-molecule tracking in live cells.

## Introduction

Single-molecule tracking (SMT) lets researchers follow individual biomolecules in living cells to reveal their functional organization at length scales much below the diffraction limit by leveraging the high localization precision of well separated fluorescent emitters ^1-4^. SMT follows molecular motion in real time, which sets it apart from single-molecule localization microscopy (SMLM), where high-resolution images are reconstructed from many stochastic blinking events recorded on fixed samples ^5, 6^. Yet, most SMT experiments remain confined to two dimensions, thereby flattening the true three-dimensional path of a biomolecule into its two-dimensional projection. This distortion is most severe for biomolecules moving on highly curved surfaces, such as membrane proteins, whose apparent 2D motion can substantially misrepresent the distance they actually travel.

The main obstacle to three-dimensional SMT is that axial localization is far less precise than lateral localization. While lateral coordinates can be accurately derived from the centroid of a diffraction-limited point-spread function (psf), the precision for axial localization is intrinsically lower due to the elongation of the psf along the optical axis ^5, 7-9^. Several approaches improve axial precision by encoding z position in fluorescence intensity or psf shape, including total internal reflection (TIR) excitation ^10-12^, MINFLUX ^13^, astigmatic imaging ^14, 15^, engineered psfs ^16-18^ and interferometric methods ^19, 20^. These methods can provide high precision but often require dedicated illumination, detection or optical components, which places them out of reach for many laboratories working with standard single-molecule microscopes.

Here we present 3D-ISOTRAC, a method for single-molecule tracking with isotropic three-dimensional localization precision below 15 nm, which uses any conventional TIR-based single-molecule microscope. 3D-ISOTRAC reads out a fluorophore’s z-position from the detailed shape of its PSF, recorded under optical conditions chosen to maximize axial information. The key idea is to deliberately defocus the fluorophore, which makes the psf shape highly sensitive to minute axial displacements ^21, 22^. For fluorophores close to the glass-water interface, supercritical-angle fluorescence enhances the axial dependence even further ^23, 24^. We benchmark 3D-ISOTRAC against Cramer-Rao lower-bound (CRLB) predictions of the localization precision ^25^, and use DNA nanostructures as molecular rulers to validate the predictions of nanoscale z-distances. To showcase its power as research tool, we apply 3D-ISOTRAC to T-cell receptor (TCR) dynamics in living T-cells. The resulting trajectories follow the receptor across curved microvillar membranes, reveal restricted diffusion at cell edges and distinguish plasma-membrane-associated from endocytosed TCRs in the immunological synapse. Together, these results establish 3D-ISOTRAC as an accessible route to high-precision three-dimensional tracking in live cells.

## Results

### Principle of 3D-ISOTRAC

3D-ISOTRAC is designed to recover the full three-dimensional trajectory of biomolecules using the varying shapes of the psf to infer the z-position of the fluorophores (**Fig. 1**), thereby overcoming the limitation of conventional two-dimensional SMT. We exemplified this by a hypothetical trajectory of a membrane protein diffusing at the surface of a cellular microvillus, a cylindrical cellular protrusion which is typical for a variety of cells. The psf shape hardly varies during the axial movement of the protein, and consequentially the circular cross-section of the microvillus is hardly visible due to the poor axial localization precision (**Fig. 1, left**). In contrast, by deliberately defocusing the sample by 450nm, the same trajectories show substantial changes of the psf shape, yielding improved localization precision; the microvillus circle is now clearly visible (**Fig. 1, right**).

**Fig. 1.**
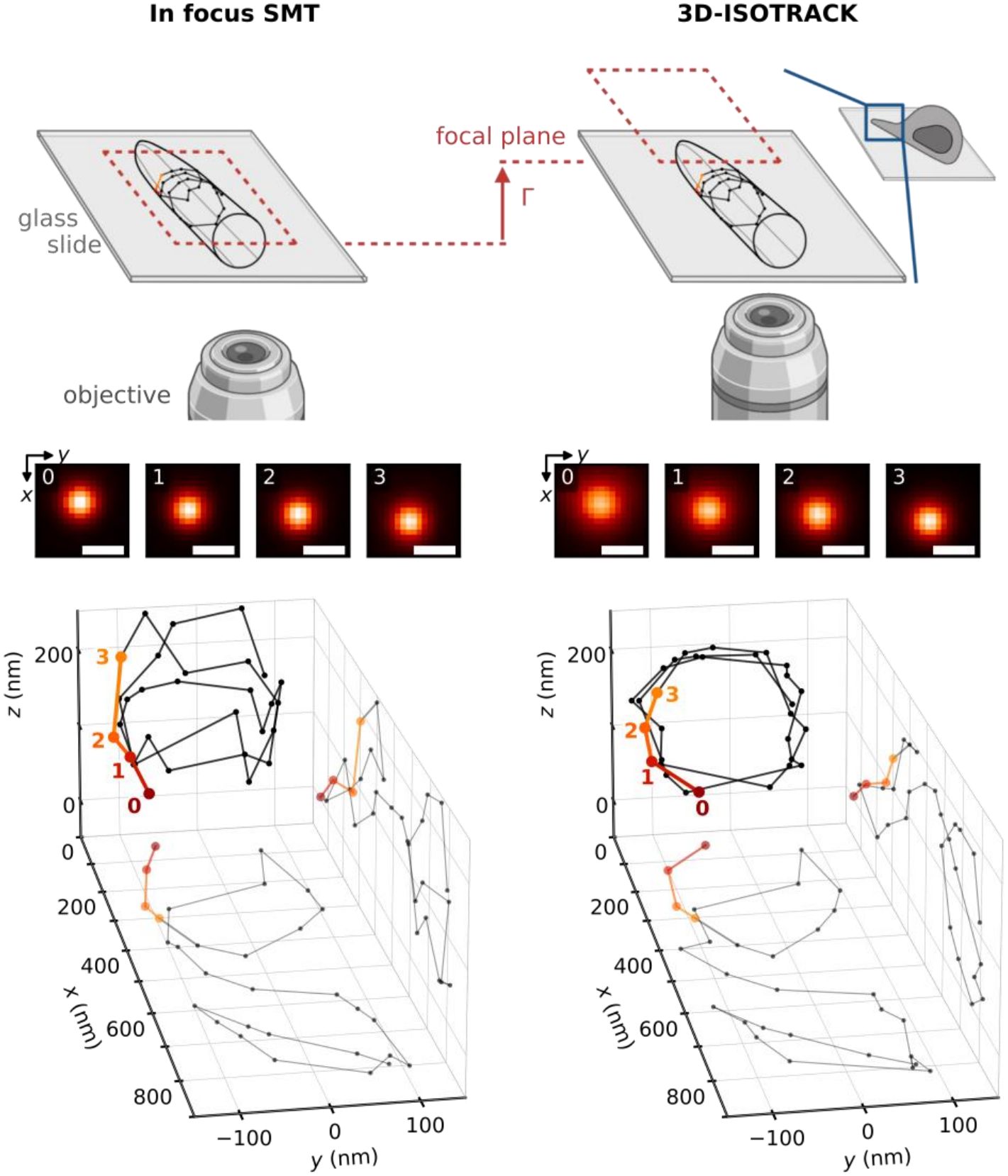
Principle of 3D-ISOTRACK. In focus SMT (**top left**) of a hypothetical membrane protein trajectory on a cylindrical microvillus cannot correctly resolve axial movement. The psf shape barely changes along the trajectory, as exemplified here by 4 single molecule images simulated at different x-, y-, and z-positions (**middle left**). The circular cross-section of the microvillus is not recoverable due to poor axial localization precision (**bottom left**). In 3D-ISOTRACK (**right**), the objective is shifted towards the coverslip, thereby shifting the focal plane above the position of the dye molecule (**top right**). The psf shape of the same trajectory now changes with axial position (**middle right**), and axial localization precision increases substantially. The microvillus circumference is clearly resolved (**bottom right**). The psfs were simulated using a focal plane in the middle of the hypothetical microvillus (**Γ** = **100** nm, **left**) and with a defocusing of **Γ** = **450** nm (**right**). To depict a realistic trajectory, we assumed a localization precision as given by the CRLB for a molecule that moves within the cylindrical surface. (Scalebars: 500 nm)

### Localization precision approaches the theoretical limit

We first quantified the three-dimensional localization precision. We calculated the Cramer-Rao lower bound (CRLB) ^25, 26^, while accounting for supercritical-angle fluorescence and experimentally measured optical aberrations of our microscopy setup (**Fig. 2a-c**). For fluorophore Abberior StarRed under the selected defocus conditions, the predicted localization precision depends on the detected photon number and becomes nearly isotropic in x, y and z, reaching approximately 10-20 nm over the experimentally relevant signal range. Because the photon budget of a single dye molecule is ultimately limited by photobleaching, the attainable precision must be balanced against trajectory length; the corresponding mean trajectory lengths are therefore shown alongside the CRLB analysis (c.f. **Supplementary Fig. 1** for analysis of trajectory length).

**Fig. 2.**
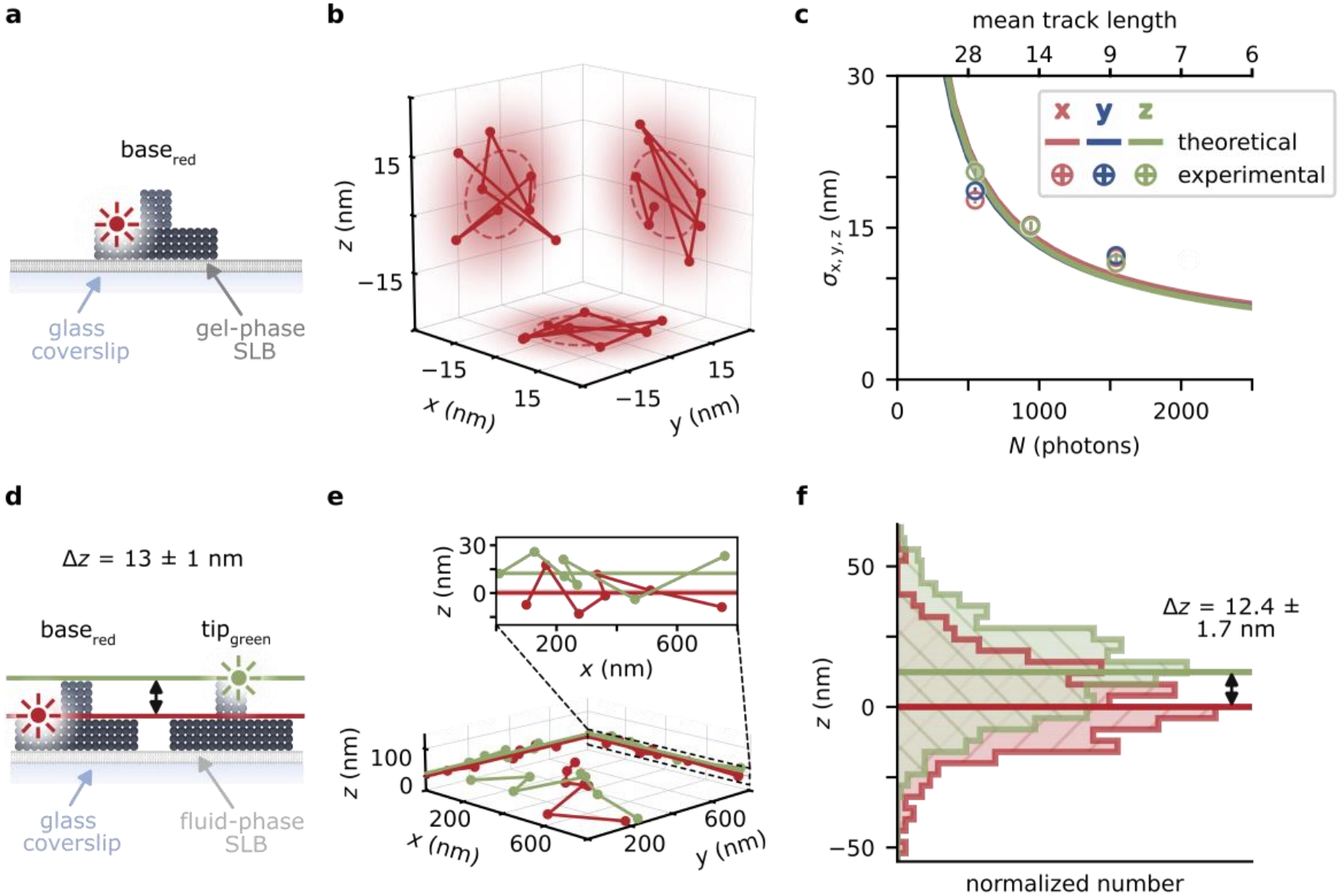
Localization precision and validation of axial distances using 3D-ISOTRACK. **a**, To estimate the localization precision, nanostructures base_red_ (labelled with Abberior StarRed) were anchored to a glass-supported gel-phase lipid bilayer. **b**, Projection of an exemplary single molecule trajectory onto the xy, xz, and yz planes. The experimentally determined localization precision *σ*_x_ = 12.0 nm, *σ*_y_ = 12.3 nm and *σ*_z_ = 11.5 nm are shown as 2D elliptical Gaussian shaded areas; *σ*_x_, *σ*_y_ and *σ*_z_ are indicated as dashed ellipses. **c**, CRLB curves as measure for the theoretically predicted precision. Experimentally determined *σ*_x_, *σ*_y_ and *σ*_z_ values are shown for different mean signals *N*. On the top x-axis we included the mean length of single molecule trajectories for the corresponding values of *N*. **d – f**, For the validation of axial distances, we anchored nanostructures base_red_ and tip_green_ on a fluid-phase SLB. The fluorophores on the two nanostructures are separated by Δ*z* = 13 ± 1 nm in the axial direction. **e**, Projection of exemplary single molecule trajectories of base_red_ and tip_green_ including the median values of all z-positions as horizontal lines on the xz and yz planes. The inset shows a zoom-in of the xz plane. **f**, Color-corrected normalized histograms of all recorded z-positions (*N*_red_ = 302 localizations, *N*_green_ = 796 localizations ). When comparing the median values (full lines), we determined a displacement of Δ*z* = 12.4 ± 1.7 nm.

We experimentally tested these predictions using fluorescently labelled DNA nanostructures immobilized on gel-phase supported lipid bilayers, for which lateral and axial motion is negligible (*D* < 0.005 μm^2^/s). Localization precision was estimated from the positional standard deviation within individual trajectories and averaged across trajectories; to systematically vary the average single molecule brightness we illuminated the sample with different excitation intensities. The measured x, y and z precisions closely followed the theoretical prediction (**Fig. 2c, Supplementary Fig. 2**).

### DNA nanostructures validate axial distance measurements

For axial coordinates to be useful for quantitative analysis, differences between them must correspond to true physical distances. We therefore tested whether axial coordinate differences measured by our method reflect actual z-distances in the sample. As validation sample, we used two-level DNA origami ziggurats anchored to fluid supported lipid bilayers ^27^. Fluorophores were positioned either on the rectangular base or on the elevated tip of the DNA origami, yielding an axial separation Δ*z* = 13.0 ± 1.0 nm ^27^ (**Fig. 2d, Supplementary Fig. 3**), while the nanostructures remained free to diffuse laterally in the membrane (**Supplementary Fig. 4**). Abberior StarRed (“red”) and Cy3 (“green”) labels were placed on defined levels to generate base_red_, base_green_ and tip_green_ structures. We first recorded base_red_ and base_green_ anchored to the same SLB to register the two color channels (**Supplementary Fig. 5**). In a second experiment, we imaged base_red_ and tip_green_ constructs anchored to the same SLB (**Fig. 2e**). The color-corrected z-position distributions of the second experiment yielded a median axial separation of Δ*z* = 12.4 ± 1.7 nm (**Fig. 2f**), demonstrating nanometer-scale recovery of known relative heights of diffusing nanostructures.

**Figure 3.**
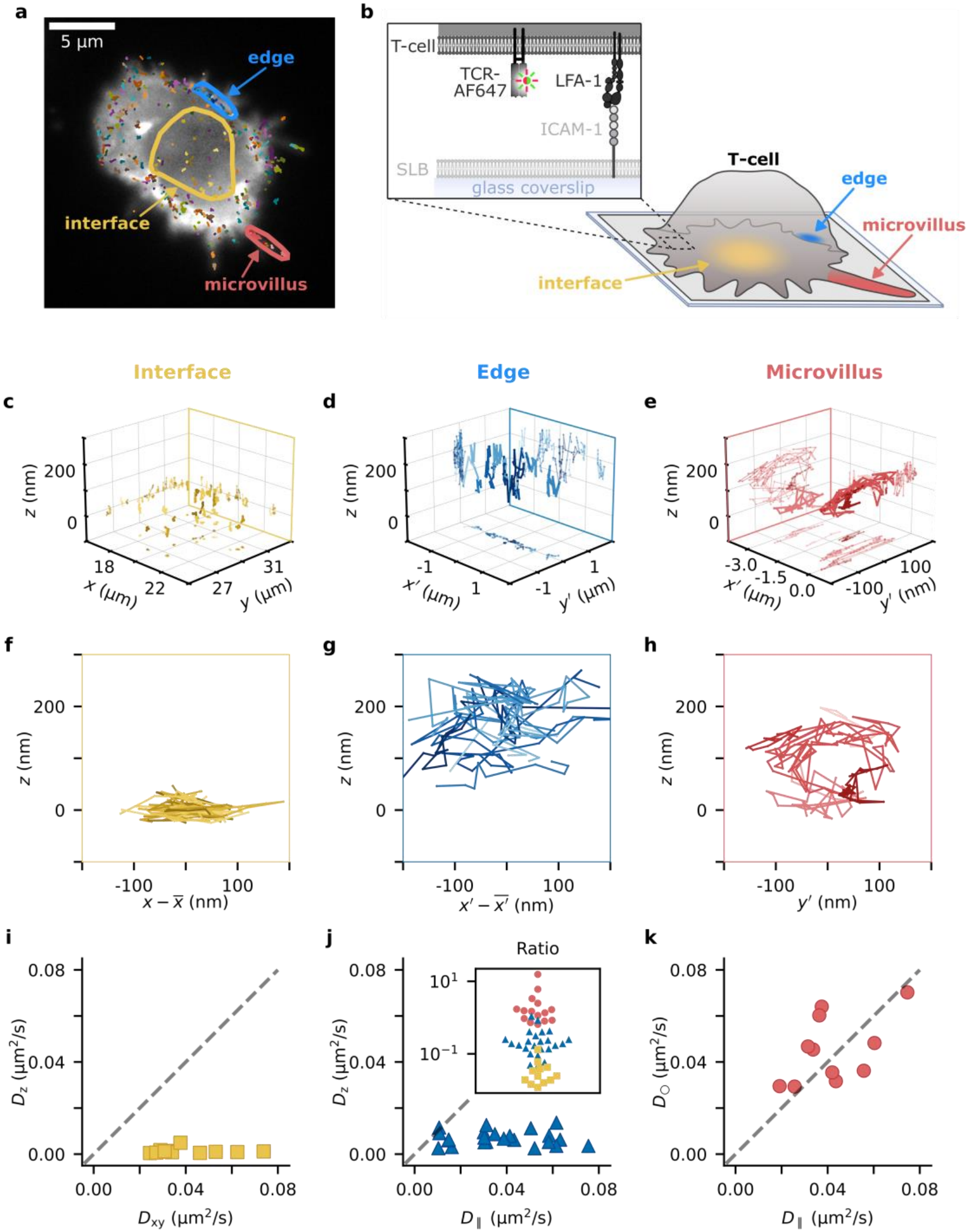
Three-dimensional TCR diffusion on resting T-cells. **a**,Representative TIRF image with overlaid TCR single-molecule trajectories and **b**, sketch of a resting T-cell. Three characteristic regions are highlighted: the interface of the T-cell with the SLB (yellow), the T-cell edge (blue) and microvillar regions (red). **c-e**, Examples of three-dimensional trajectories in the three regions. **f-h**, Projections of single-molecule trajectories onto the xz (**f**), x’z (**g**) and y’z (**h**) plane. In **f**, and **g**, trajectories were centered in the x- and x’-direction. **i-k**, Diffusion analyses for the indicated regions. The dashed grey lines indicate identical diffusion in the two directions. The inset in panel **j**, shows the ratio of the diffusion constant on the y-axis to the corresponding diffusion constant on the x-axis for the three different regions. (**f, i:** 388 trajectories, 12 regions, 12 cells; **g, j:** 271 trajectories, 24 regions, 12 cells; **h, k:** 119 trajectories, 15 regions, 9 cells)

**Figure 4.**
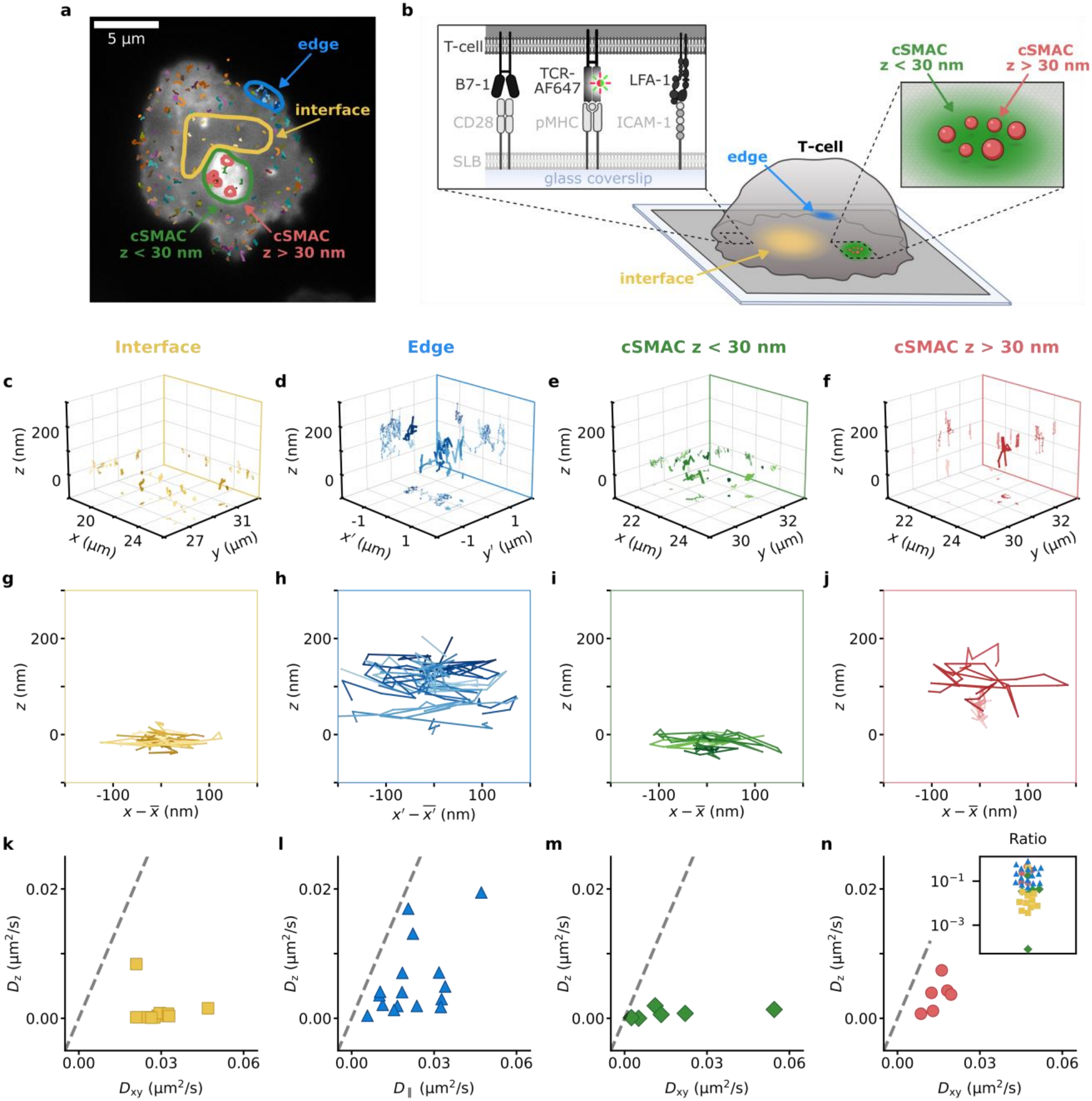
Three-dimensional TCR dynamics in the immunological synapse of activated T-cells. **a**, Representative TIRF image with overlaid TCR single-molecule trajectories and **b**, sketch of an activated T-cell. Four characteristic regions are highlighted: the interface of the T-cell with the SLB (yellow), the T-cell edge (blue) and the cSMAC. In the cSMAC the TCR trajectories were grouped into two populations depending on the axial position, a proximal population with z < 30 nm (green) and a distal population at z > 30 nm (red). **c-f**, Examples of three-dimensional trajectories in the four characteristic regions. **g-j**, Projections of single-molecule trajectories onto the xz (**g, i, j**) and x’z (**h**) plane. Trajectories were centered in the xx’ direction. **k-n**, Diffusion analyses of trajectories in the four regions. The dashed grey lines indicate identical diffusion in the two directions. The inset in panel **n**, shows the ratio of the diffusion constant on the y-axis to the corresponding diffusion constant on the x-axis for the four different regions. (**g**,**k:** 282 trajectories, 11 regions, 11 cells; **h**,**l:** 133 trajectories, 16 regions, 12 cells; **i**,**m:** 78 trajectories, 6 regions, 6 cells; **j**,**n:** 86 trajectories, 6 regions, 6 cells)

### 3D-ISOTRAC resolves TCR motion on resting T-cells

To illustrate the potential of 3D-ISOTRACK for addressing biological questions, we investigated how the TCR diffuses at the nanoscale in the plasma membrane of living, resting T-cells. Because TCR trajectories both report receptor m obility and trace the local membrane geometry, they provide a stringent test of three-dimensional tracking in a structurally heterogeneous live-cell membrane. Resting T-cells were seeded onto fluid SLBs functionalized with the adhesion molecule ICAM-1 ^28^ as well as base_green_ as reference for the z-position of the SLB. TCRs were labelled with an AF647-conjugated single-chain antibody fragment as described previously ^29^. We used photoconversion via 532 nm illumination to generate sparse emitters in the tracking channel ^30^, while retaining the unconverted signal for a diffraction-limited image of the TCR distribution. A representative T-cell and the corresponding three-dimensional trajectories are shown in **Fig. 3a, b**; the total recording of this cell took 23.8s.

We analyzed three characteristic regions: the cell-bilayer interface, the cell edge and microvilli. The unconverted TCR signal in the red color channel was used for identifying the different regions. When we restricted the analysis to TCR molecules located at the interface between the T-cell and the SLB (**Fig 3c, f, i**), we recovered the expected preferential lateral diffusion in the xy plane (*D*_xy_), yielding only minute axial components in those regions (*D*_z_). Still, the presence of non-zero axial mobility in the interface region is noteworthy and likely reflects displacements of TCR molecules in membrane regions that are inclined against the focal plane; the small value of *D*_z_ indicates that such inclined membrane segments are rare.

We further investigated TCR motion at the edge of the contact area between the T-cell and the SLB (**Fig. 3d, g, j**). In these regions, the plasma membrane shows strong curvature perpendicular to the circumference of the cell. We asked whether this curvature affects TCR mobility by separately quantifying diffusion in the direction of curvature versus diffusion perpendicular to the direction of curvature. To this end, we parameterized the membrane contour by a one-dimensional polynomial and treated displacements parallel to the cell edge (x’ coordinate, longitudinal direction) separately from axial displacements (z coordinate, tangential direction). Longitudinal diffusion ( *D*_∥_ ) was similar to results obtained at the T-cell interface. Tangential diffusion (*D*_z_), however, was strongly reduced, indicating the presence of a diffusion barrier that restricts TCR movement across the edge geometry ^31^, thereby largely separating the TCR population within the interface from that in the remainder of the T-cell.

Microvilli provide a more stringent test for 3D-ISOTRACK because their membrane is continuously curved on the scale of the trajectory (**Fig. 3e, h, k**). For analysis, we decomposed the TCR motion into a component along the microvillus axis (x’ coordinate, longitudinal direction) and a component around its circumference (yz coordinates, tangential direction). Projection of all trajectories into the cross-sectional plane traced the microvillar surface directly (**Supplementary Fig. 6**). Diffusion coefficients in longitudinal (*D*_∥_) and tangential direction (*D*_o_) were similar and matched the value obtained at the interface. The curvature of microvilli, hence, does not suffice to induce anisotropy in TCR diffusion, contrary to the cell edge regions. In addition, our finding argues against strong directional coupling of the tracked TCRs to the highly anisotropic actin bundles within microvilli ^32^.

### 3D-ISOTRAC distinguishes membrane-associated and internalized TCRs after activation

We finally investigated TCR mobility in the plasma membrane of T-cells specifically activated via supported lipid bilayers presenting the TCR-ligand MHC loaded with activating peptide (pMHC), the adhesion molecule ICAM-1, and the co-stimulatory molecule B7-1 ^29, 33^. The TCR recognizes pMHC and initiates signaling events that culminate in the formation of an immunological synapse, TCR microclusters and the central supramolecular activation cluster (cSMAC), in which receptors are concentrated and subsequently internalized ^34-36^ (**Fig. 4a, b**). Additionally, the bilayer was functionalized with base_green_ as reference for the axial position of the SLB. In the interface region outside the cSMAC, TCR mobility at the cell-bilayer interface showed similar behavior to that observed in resting T-cells (**Fig. 4c, g, k**): lateral diffusion exceeded the axial diffusion by approximately two orders of magnitude. Of note, the magnitude of lateral diffusion (*D*_xy_) was approximately twofold reduced compared to resting T-cells, likely reflecting coupling of the TCR to the cytoskeleton upon T-cell activation ^37-39^. At the cell edges (**Fig. 4d, h, l**), TCR mobility showed a similar trend as in resting T-cells: longitudinal mobility (*D*_∥_) was similar to the mobility at the interface, but tangential mobility (*D*_z_) was strongly reduced.

Within the cSMAC, the axial coordinate separated two populations: Molecules within 30 nm of the coverslip (**Fig. 4e, i, m**) showed reduced lateral mobility (*D*_xy_) compared to the rest of the interface, and very little axial motion (*D*_z_). We interpret these molecules as a heterogeneous population of free and microcluster-associated TCRs. However, we also detected a second population at z > 30 nm, too distant from the SLB to represent plasma-membrane TCRs (**Fig. 4 f, j, n**). These TCRs likely reside in endocytic vesicles internalized by the T-cell ^36^. Diffusional analysis revealed low but substantial three-dimensional motion (*D*_z_), quantitatively slightly smaller than their lateral diffusion (*D*_xy_); of note, we did not observe directed transport of these vesicles. The observed substantial mobility is quantitatively similar e.g. to the diffusional motion of granules, as it occurs in the neuronal growth cone ^40^, but differs from the motion of synaptic vesicles which is two orders of magnitude slower ^41^. Together, our data indicates weak confinement but no tight tethering to cytoskeletal filaments of endocytosed TCR vesicles within the 3D structure of the cSMAC. From a methodological perspective, the axial information provided by 3D-ISOTRAC distinguishes receptor populations that overlap in conventional two-dimensional imaging but occupy different compartments within the immunological synapse.

## Discussion

We report here the development, validation and application of an easy-to-implement method for the 3-dimensional tracking of single fluorescently labelled biomolecules at isotropic resolution of 15 nm. To achieve this we leverage defocused imaging, which allows for trading a small amount of lateral precision for a substantial gain in axial precision. In the following, we provide a brief guide for the user to implement 3D-ISOTRACK on a conventional single molecule fluorescence microscopy system.

1. Correct knowledge of the psf shape: Only when the psf is precisely known, the mathematical inversion becomes feasible at sufficient quality. The formalism introduced by Axelrod ^23^ provides a mathematical description of the intensity distribution generated by fluorophores located at an interface and imaged through an objective of known numerical aperture under ideal conditions. To obtain an appropriate psf model for experimental data, however, aberrations introduced by the imaging system must also be considered. This can be achieved by incorporating experimentally determined Zernike coefficients into the phase distribution in the back focal plane of the objective (see Materials and Methods, sections *defocused imaging* and *psf vectorial model*). Importantly, psf models must be determined separately for each color channel, as the psf shape generally varies with emission wavelength. Both the ideal psf and the aberrations of the optical system are wavelength dependent. Consequently, the CRLB likewise depends on the emission wavelength (see also **Supplementary Fig. 2**). Experimentally, sufficient rotational mobility of the fluorophores must be ensured, because the psf model depends on the orientation of the fluorophore emission dipole ^23^. In the present study, the rotational dynamics of both the DNA nanostructures (**Fig. 2**) and the TCR (**Figs. 3 & 4**) were sufficiently fast to avoid detectable orientation-dependent effects. Limited rotational mobility can be identified by close inspection of individual single-molecule signals, as fluorophores with restricted dipole rotation produce asymmetric patterns in defocused images ^42^. Finally, also the camera pixel size effects must be selected carefully. Pixels that are too large undersample the psf and therefore prevent its accurate characterization, whereas excessively small pixels distribute the detected photons over an unnecessarily large number of pixels, thereby reducing the signal-to-noise ratio per pixel (**Supplementary Fig. 7**).
2. Setting and holding the focal plane. 3D-ISOTRACK determines the axial position relative to the focal plane; therefore, maintaining stable focal-plane alignment is critical. Residual focal-plane fluctuations add directly to the variance of the axial localization and, if occurring on slow timescales, can lead to spurious trajectories. To achieve a given axial localization precision, focal-plane fluctuations should remain substantially below the corresponding CRLB. In the present study, we achieved an axial precision of *σ*_z_ ≈ 15 nm, requiring focal-plane stability better than approximately 5 nm. The stability specifications of commonly available commercial systems are typically less stringent and would therefore be insufficient. In contrast, our custom-built implementation is straightforward to implement and achieves residual focal-plane fluctuations of only 0.72 nm (**Supplementary Fig. 8**). Accurate setting of the absolute focal-plane position is less critical, as it affects only the values of the CRLBs, which are rather insensitive to small changes in defocus. Consequently, it suffices to adjust the focal plane manually, after which the desired defocus position can be reached using a z-piezo.
3. Diffusional psf broadening. Notably, lateral diffusion during the illumination time broadens the effective psf, thereby introducing a bias in the estimated axial position. **Supplementary Fig. 9** illustrates this effect using Monte Carlo simulations of lateral diffusion. The simulations indicate that diffusion-induced biases become relevant when *D* · *t*_ill_ > 0.001 μm^2^, where *D* is the lateral diffusion coefficient and *t*_*ill*_ is the illumination time. This issue can be addressed in two ways. First, the illumination time can be reduced such that *D* · *t*_ill_ < 0.001 μm^2^. Alternatively, the effect can be corrected computationally. Such a correction is feasible because the axial-position bias varies monotonically with the diffusion coefficient, allowing for a unique inverse mapping to recover the unbiased axial position.
4. Density of fluorescent signals. In SMT experiments, the density of fluorescent emitters must be sufficiently low to ensure that individual signals can be identified as spatially well-separated spots. When spots overlap, most localization algorithms fail to reliably distinguish the underlying emitters, often resulting in inaccurate localizations. This consideration is particularly important for 3D-ISOTRACK, as its psfs are larger than those obtained in conventional in-focus imaging, increasing the likelihood of spot overlap at a given emitter density.
5. Combination with overview images. For many applications, it is advantageous to combine 3D-ISOTRACK with conventional fluorescence microscopy to obtain an overview of the sample, as done here for the T-cell experiments (**Figs. 3 & 4**). This requires splitting the emission into two color channels: a defocused channel for 3D-ISOTRACK and an in-focus channel for conventional imaging. Common dual-view systems allow the two focal planes to be adjusted independently via separate tube lenses.
6. We provide software as a Python package to automatically determine the 3D coordinates for the recorded defocused images, available under https://github.com/simo343/mlegpu.

## Conclusions

In conclusion, 3D-ISOTRAC provides a simple and broadly accessible route to near-isotropic three-dimensional single-molecule tracking with localization precision of 15 nm. The method relies on deliberate defocusing and quantitative psf-shape analysis, enhanced by supercritical-angle fluorescence near the coverslip, and can be implemented on conventional TIR-based single-molecule microscopes without specialized interferometric detection or engineered optical components. After calibration of the experimental psf and maintenance of stable focus, 3D-ISOTRAC achieves precision close to theoretical limits and accurately resolves nanometer-scale axial distances. Its application to the TCR demonstrates that this readily adoptable approach can quantify molecular motion on curved membranes, detect diffusion barriers at cell edges, and discriminate spatially distinct membrane-associated and internalized receptor populations in living cells.

## Methods

### Reagents

Unmodified DNA oligonucleotides (Integrated DNA Technologies, Belgium); 3’-Cy3-modified DNA oligonucleotide (Integrated DNA Technologies, Belgium); 3’-KK114-modified DNA oligonucleotide (biomers.net GmbH, Germany); 5’-cholesterol-tetraethyleneglycol-modified DNA oligonucleotides (Eurogentec, Belgium); single-stranded scaffold DNA type p7249 isolated from M13mp18 (tilibit nanosystems, Germany); UltraPure™ TAE Buffer, 10X (Thermo Fisher Scientific, USA); MgCl_2_ (1 M) (Thermo Fisher Scientific, USA); Tris (1 M pH 8.0) (Thermo Fisher Scientific, USA); Sodium Acetate (3M), pH 5.5, RNase-free (Thermo Fisher Scientific, USA); EDTA (0.5 M pH 8.0) (Thermo Fisher Scientific, USA); Bromophenol Blue (B0126, Sigma-Aldrich, USA); Glycerol (G5516, Sigma-Aldrich, USA); agarose broad range, 100 g (Carl Roth GmbH + Co. KG, Germany); DNA origami folding buffer: 5xTAE supplemented with 160 mM MgCl_2_; DNA origami purification buffer: 1x TAE supplemented with 10 mM MgCl_2_; 10x gel loading buffer: 40 mM Tris, 20 mM Acetate, 1 mM EDTA, 32 mM MgCl_2_, 0.25% (w/w) bromophenol blue, 60% (v/v) glycerol; DAPI (4’,6-diamidino-2-phenylindole dihydrochloride; Roche Diagnostics GmbH, Germany) dissolved in deionized H_2_O at 1 mg/mL; 1x DPBS (Dulbecco’s phosphate buffered saline; Merck KGaA, Germany); 10x DPBS (Dulbecco’s phosphate buffered saline; Merck KGaA, Germany); HBSS (Hank’s buffered saline solution, Merck KGaA, Germany); DPPC (1,2-dipalmitoyl-sn-glycero-3-phosphocholine; Avanti Polar Lipids, Inc., USA); DOPC (1,2-Di-(9Z-octadecenoyl)-sn-glycero-3-phosphocholin; Avanti Polar Lipids, Inc., USA); DGS-NTA(Ni) (1,2-dioleoyl-sn-glycero-3-[(N-(5-amino-1-carboxypentyl)iminodiacetic acid)succinyl] (nickel salt); Avanti Polar Lipids, Inc., USA); T-cell medium: RPMI 1640 (Life technologies, USA) supplemented with 10% FCS (fetal calf serum, Biowest, France), 100 U/mL penicillin/streptomycin (Gibco, Life technologies, USA), 2 mM L-glutamine (Gibco, Life technologies, USA), 1 mM sodium pyruvate (Gibco, Life technologies, USA), 0.1 mM non-essential amino acids (Lonza, Switzerland) and 50 µM β-mercaptoethanol (Life technologies, USA); Histopaque-1119 (Merck, USA); Alexa Fluor 555 C_2_ Maleimide (Thermo Fisher Scientific, USA); Alexa Fluor 647 C_2_ Maleimide (Thermo Fisher Scientific, USA);

### Protein Expression and Refolding

Expression of TCR β-reactive H57 single chain fragment (scF_v_) (J1, GenBank: MH045461.1) was performed as described previously ^33^. Briefly, scF_v_ was expressed in *E. coli* BL-21 inclusion bodies and refolded via dialysis in vitro. After purification using size exclusion chromatography, scF_v_ was site-specifically labeled with Alexa Fluor 647 C_2_ maleimide (Thermo Fischer Scientific, USA).

Expression of I-E^k^ was done as described in ^33^. In short, I-E^k^ α-His_6_ and I-E^k^ β-His_6_ were expressed in *E. coli* inclusion bodies and refolded with space-holder peptide (ANERADLIAYL[ANP]QATK). Following purification, the peptide was exchanged for MCC (ANERADLIAYLKQATKGGSC) and purified again. It was stored at -20°C in 1xDPBS and 50% glycerol.

Murine recombinant B7-1-10xHis and ICAM-1-10xHis were purchased from Sino Biological (China).

### DNA Nanoprobe Design, Folding and Purification

DNA nanostructures were adapted from a previously published structure ^27^ using Cadnano2 ^43^. Each structure consists of a rectangular base connected to a rectangular tip (**Supplementary Fig. 3**). We equipped the nanostructures with nine cholesterol moieties to ensure lipid-anchor mediated binding to SLBs. By placing two fluorophores (Abberior StarRed “red” or Cy3 “green”) at defined positions either on the base or the tip, we designed three constructs: “base_red_”, “base_green_” and “tip_green_”.

For DNA nanostructure assembly single-stranded M13mp18 DNA scaffold (final concentration of 20 nM) was mixed with a 10-fold excess of unmodified DNA staple strands (**Supplementary Table 1**), 10-fold excess of DNA strands with handle sequences (**Supplementary Table 1**) and a 100-fold excess of 3’-fluorophore modified DNA oligonucleotide (**Supplementary Table 2**) over the scaffold concentration in 1x TAE buffer supplemented with 16 mM MgCl_2_. The folding mixture was subjected to a defined thermal protocol in a thermocycler (LineGene 9600 Plus, Biozym, China) to allow annealing from 75°C to 4°C (**Supplementary Table 3**). Correctly folded nanostructures were separated from excess staple strands by electrophoresis with a 1.5% agarose gel in 1x TAE buffer supplemented with 10 mM MgCl_2_. 1x loading buffer and 35 µg/mL DAPI stain were added to the mixture and the sample was loaded onto the gel. The electrophoresis was run at 60 V (3 V/cm) for 90 min} on ice. Gel bands were visualised using a UV transluminator (M-20V, UVP) and the band of interest was cut out of the gel. The sample was extracted by squeezing the gel between two glass slides and collecting the expelled liquid in a tube. The nanostructure concentration was determined with a multi-mode plate reader (BioTek Synergy H1, Agilent) by measuring the absorbance at 260 nm and 280 nm. Purified nanostructures were stored at -20°C.

### Supported Lipid Bilayer Formation

DOPC and DPPC powder were dissolved in chloroform at a concentration of 10 mg/mL and DGS-NTA(Ni) at a concentration of 1 mg/mL. To determine the localization precision in 3D (**Fig. 2a-c**), experiments were conducted using 100% DPPC vesicles. Tracking experiments using DNA nanostructures were performed on 100% DOPC vesicles. For T-cell experiments, DOPC and DGS-NTA(Ni) were mixed at a molar ratio of 98% DOPC and 2% DGS-NTA(Ni). Vesicles were prepared at a concentration of 125 µM. Lipid solutions were added accordingly to a glass tube (Fiolax) and chloroform was evaporated under N_2_ flow for 10 min. 1 mL of 10x DPBS was added, and the mixture was resuspended. The tube was sealed with Parafilm© (Amcor) and sonicated for 10 min (Emmi-D40, EMAG Technologies©) to form vesicles.

Glass slides (MENZEL-Gläser Deckgläser 24x60 mm #1.5, Thermo Fisher Scientific, USA) were treated with air plasma in a plasma cleaner (Harrick Plasma) for 2.5 min to ensure hydrophilisation of the glass surface. Slides were fixated on Nunc™ Lab-Tek chambers (LTC) (Thermo Scientific™) with eco-sil extrahart Addition-curing duplicating silicone (picodent©). To form SLBs, 200 µl of the vesicle suspension were added to each well, incubated for 20 min at room temperature and washed with 25 mL 1x DPBS. For experiments to determine the localization precision, two separate SLBs were incubated with 20 nM cholesterol-TEG-oligomer and either 8 pM base_red_ or 4 pM tip_green_ for 60 min (**Fig. 2a-c**). For 3D tracking calibration, two experiments were performed: for experiment i) 20 nM cholesterol-TEG-oligomer, 4 pM base_red_ and 4 pM base_green_ (**Supplementary Figure 5**) were incubated on the same SLB for 60 min; for experiment ii) 20 nM cholesterol-TEG-oligomer, 4 pM base_red_ and 4 pM tip_green_ (**Fig. 2d-f**) were incubated under the same conditions. For T-cell experiments, negative (“resting conditions”) and positive (“activating conditions”) control SLBs were prepared. For both, SLBs were incubated with 20 nM cholesterol-TEG-oligomer, 2 pM base_green_ and 60 ng/mL ICAM-1 for 60 min (**Fig. 3**). The positive controls additionally contained 20 ng/mL pMHC and 100 ng/mL B7-1 throughout the incubation period (**Fig. 4**). After incubation, SLBs were washed with 25 mL 1x DPBS. For T-cell experiment, 1x DPBS was exchanged with HBSS directly before measurement.

### Animal Model and Ethical Compliance Statement

5c.c7 αβ TCR-transgenic mice (Tg(Tcra5CC7,Tcrb5CC7)IWep, PMID: 1328464) were bred onto the B10.A background. Mice were housed under 22°C, 53% relative humidity, 12h dark-light cycle in the pathogen-free facility at the Medical University of Vienna, Austria. Mice were randomly selected (gender-mixed; 8-12 weeks old) and sacrificed for isolation. Spleens were harvested after cervical dislocation by trained mouse house personnel. Animal breeding and euthanasia were evaluated by the ethics committees of the Medical University of Vienna and approved by the Federal Ministry of Science, Research and Economy, BMWFW (BMWFW-66.009/0378-WF/V/3b/2016). All procedures were performed in accordance with Austrian law (Federal Ministry for Science and Research, Vienna, Austria), the guidelines of the ethics committees of the Medical University of Vienna and the guidelines of the Federation of Laboratory Animal Science Associations (FELASA), which match those of Animal Research: Reporting In Vivo Experiments (ARRIVE).

### Mouse T-cells

Mouse T-cells were obtained from 5c.c7 transgenic mice ^44^. After harvesting the spleens, cells were isolated and stimulated with 2 µM C18 reverse-phase high-performance liquid chromatography (HPLC)-purified MCC (88-103) peptide (sequence: ANERADLIAYLKQATK, Intavis, Germany) in T-cell medium (RPMI 1640 containing 10% FCS, 100 U/mL penicillin/streptomycin, 2 mM glutamate, 1 mM sodium pyruvate, 1x non-essential amino acids, and 50 µM mercaptoenthanol) at 37°C in an atmosphere of 5% CO_2_. On day 2, the culture volume was doubled and supplemented with 100 U/mL IL-2. On days 3 and 5, cultures were passaged at a 1:1 ratio. On day 6, dead cells were removed by centrifugation through a cushion of Histopaque-1119. On days 7-9, mouse T-cells were used for experiments.

### Staining of T-cell Receptors

Labeling of T-cell receptors was achieved by first washing 10^6^ T-cells twice with 2 mL of HBSS and centrifugation at 300 RCF for 3 min. After washing, T-cells were labeled with AF647-H57-scF_v_ for 15 min on ice. T-cells were again washed with 2 mL of HBSS and centrifuged at 300 RCF for 3 min. Cells were stored on ice and used for up to two hours for experiments.

### Microsphere Sample

Fluorescent microspheres (TetraSpeck™ Microspheres, 0.1 μm, fluorescent blue/green/orange/dark red, Thermo Fisher Scientific) were used for aberration and registration measurements. Similar to SLB formation, glass slides were treated with air plasma for 2.5 min and mounted on a LCT using eco-sil extrahart addition-curing silicone. 100 μL of ultrapure water were added to each well. Before use, microspheres were sonicated for 3 min and the wells of the LTC were supplemented with 10, 5, 1, or 0.5 μL of the microsphere stock to generate four concentrations. Following 10 min incubation, the solution was replaced with 150 μL of poly-D-lysine (PDL) solution (0.1 mg/mL in DPBS). PDL was incubated for 10 min, wells were rinsed with DPBS, and 500 μL DPBS was retained in each well for imaging. The sample was stored at 4°C and reused for several months.

### Single Molecule Microscopy Setup

For imaging, a home-built fluorescence microscopy setup was used as described previously ^22^. Briefly, the imaging setup was equipped with a high NA objective (Olympus UPlanApo 100×/1.5 NA, Evident Corporation, Japan) and a sCMOS camera (ORCA-Fusion, Hamamatsu Photonics K.K., Japan). Samples were illuminated with 532 nm and 640 nm lasers (100 mW nominal laser power, OBIS Laser box, Coherent, USA). The setup was operated in total internal reflection (TIR) configuration (iLas 2, Gataca Systems SAS, France). A quad dichroic mirror (Semrock Di01-R405/488/532/635, IDEX Health & Science LLC, West Henrietta, NY, USA) and an emission filter (ZET405/488/532/642m, Chroma Technology Corp., USA) were placed in the upper deck of the microscope body to filter the lasers. The emission was split into two color channels using a Laser Beamsplitter H 643 LPXR Superflat, 650/SP BrightLine HC Shortpass Filter and 690/70 H Bandpass Filter (AHF analysentechnik AG, Germany) and imaged side by side on the camera chip. Illumination settings and image recording were operated with VisiView® (Visitron Systems, Germany). Additionally, a focus-hold system was implemented to maintain constant focus during imaging. For this, a 785 nm laser diode was totally internally reflected at the coverslip and captured by a sCMOS camera (Basler AG, Germany). Vertical (z-axis) movement of the sample lead to lateral shift of the beam on the camera chip, which was corrected using a z-piezo (P721.SL2, Physik Instrumente, Germany) mounted below the objective.

### Defocused Imaging

Defocused imaging was used to determine the 3D position of single molecules ^21^. For each experiment, the sample was brought into focus and the objective was moved towards the sample by 300-500 nm with a piezo stage (P721.SL2, Physik Instrumente, Germany). Imaging settings including illumination time, delay time and laser power can be found in (**Supplementary Table 4**). We performed all experiments at room temperature (22°C).

Additionally, a z-stack of fluorescent microspheres was recorded for each measurement day. 17 image sequences were recorded spanning ± 1.6 µm from the in-focus plane with a displacement of 200 nm between each sequence. The laser power was adjusted for each image sequence to achieve bright signals without saturating the CMOS camera.

To assess axial stability during data acquisition, *N* = 10 fluorescent microspheres were tracked over time at a frame rate of 1 frame per second in defocused mode (Γ = 450 *nm*), with the focus hold system active throughout the measurement. We referenced each z-position to the microsphere z-position in the starting frame and calculated the average over the ten microspheres. For calculating the sensitivity of the focus hold system, we used the variance of all averaged microsphere positions, 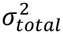, which includes contributions from fluctuations of the focus hold system, 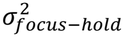, and localization errors of the determined average z-position,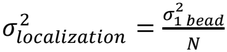, where 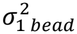 refers to the z-localization precision of a single microsphere; 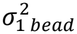 can be estimated from the variance over all microsphere positions per frame, averaged over all frames. Together, we obtained 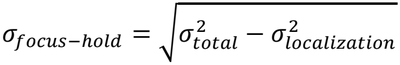 (**Supplementary Fig. 8**).

### Software Implementation

Data analysis was done using a Windows Subsystem for Linux (Ubuntu 22.04.2 LTS, GNU/Linux 6.18.33.2-microsoft-standard-WSL2 x86_64). Analysis was implemented using python programming language (v3.11.5) and following packages: *numpy* (v2.3.5) ^45^, *scipy* (v.1.17.0) ^46^, *sdt-python* (20.1.0) ^47^, *trackpy* (v0.7) ^48^, *IPython* (v8.21.0) ^49^. *Jupyterlab* (v.4.5.2) ^50^ was used as user interface. Figures and plots were created using *matplotlib* (v3.10.8) ^51^ and *seaborn* (v0.13.2) ^52^. Sketches were generated with Biorender.

### Psf Vectorial Model

Our psf calculations are based on the vectorial model developed by Axelrod ^23^, which generates a two-dimensional image of a single molecule from the following input parameters:

i. the mean vacuum emission wavelength *λ*_em_;
ii. the refractive indices of the buffer solution, coverglass, and an optional transparent dielectric layer on the coverglass;
iii. the thickness of this optional layer *d*_layer_
iv. the axial distance of the molecule from the cover glass *z*;
v. the molecular emission dipole orientation, specified by the angles ϕ, θ; and
vi. the effective pixel size of the simulated image *P*.

We extended the original model to include the signal level *N*, the background level *BG*, a defocus parameter Γ, describing the position of the objective relative to the coverglass, and an aberration coefficient vector **a**. The entries of **a** specify the amplitudes of Zernike modes, indexed according to the single-index Noll convention ^53^, that describe phase aberrations in the objective pupil. The amplitudes of the Zernike modes were determined from a z-stack of fluorescent microspheres using the Matlab application introduced in ^54^.

To represent fluorescent molecules undergoing rapid, isotropic rotational diffusion during the camera exposure, we calculate the images corresponding to three mutually orthogonal emission dipole orientations and sum their intensities. The resulting image represents the orientation-averaged intensity distribution of a single emitter.

### Localization of Single Molecules

Calculations of the point spread function (psf) model and single molecules localization were done using *mlegpu* (https://github.com/simo343/mlegpu). In a first pre-localization step we identified signals based on intensity thresholding (pre-localization settings are available in **Supplementary Table 5**) and for each signal, a 35×35 pixel subregion was extracted. In the final localization step the psf model was fitted in this 35×35 pixel subregion. The defocus of the psf model was adjusted such that the peak of the z-histogram aligned slightly above 0 nm (defocus values used for the localization are found in **Supplementary Table 5**). For each molecule we determined the position (*x, y, z*), photon signal *N*, background signal *bg*, and log-likelihood ratio (*LLR*) of the fit. Additionally, a registration matrix was calculated from fluorescent microsphere data using the *sdtpython* package. Green-channel localizations were then transformed to the red-channel coordinate system using this matrix. Localizations belonging to individual molecules were connected into trajectories using *trackpy*. The used input parameters (search range and maximum allowable gap size), for each dataset are provided in **Supplementary Table 5**. Single-molecule trajectories were filtered to remove artifacts caused by nearby molecules that were incorrectly identified as a single molecule.

### Single Molecule Localization Precision

We calculated the Cramér–Rao lower bound (CRLB) to estimate the theoretical localization precision in *x, y*, and *z* as a function of photon signal *N* and background per pixel *bg* (**Fig. 2c**):

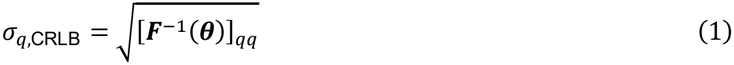

where the single-molecule Fisher information matrix is

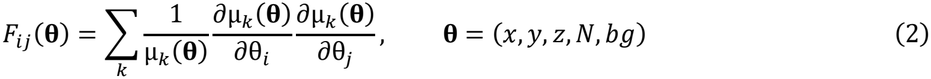

The CRLB was evaluated using experimentally determined values. Calculations were performed for Abberior StarRed (“red”) and Cy3 (“green”) over a range of defocus values (**Supplementary Fig. 2**).

To validate the theoretical CRLB predictions, we estimated the experimental localization precision by calculating the standard deviation of positions within each trajectory and averaging across all trajectories. Experimental precision was determined for three mean photon signals (*N*) (**Fig. 2c, Supplementary Fig. 2)**.

### Analysis of Height Calibration using DNA Nanostructures

To determine the height difference between DNA nanostructures, we analysed two datasets: (I) single-molecule localizations of base_red_ and base_green_ on the same SLB, and (II) base_red_ and tip_green_ on the same SLB. Dataset I served to determine the chromatic offset between the two color channels, while dataset II was used to measure the offset between nanostructures. To correct for field-dependent tilt aberrations that would lead to a z-bias across the field of view, we fitted planar surfaces to all base_red_ and base_green_ localizations from dataset I. The fitted planes were then applied to correct red and green localizations, respectively, in both datasets I and II. The residual chromatic offset between channels was calculated from the corrected positions in dataset I (**Supplementary Fig. 5**). This chromatic offset was subsequently subtracted from the nanostructure offset measured in dataset II to obtain the corrected height difference Δ*z* (**Fig. 2f**):

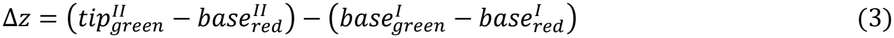

### Analysis of TCR Data

For the analysis of TCR data, single molecule localizations were divided into two categories: signals overlapping with the diffraction-limited TCR distribution (from photoconverted fluorescently labelled TCRs) and signals on the SLB (from base_green_). SLB localizations were used to calculate a planar surface, which served to correct for field-dependent tilt and to establish the SLB as a z-reference. The plane was fitted and subtracted from all localizations independently for each recording.

We analyzed TCR diffusion on different cell regions using mean squared displacement (MSD) analysis assuming Brownian motion:

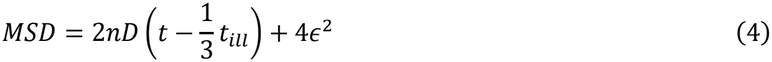

with *n* being the dimension, *D* the diffusion constant and *ϵ* the positional accuracy ^3^.

In resting conditions, we examined three regions of interest: i) the interface between a T-cell and the SLB, ii) the T-cell edge and iii) microvilli:

i. To analyze diffusion in the interface, we determined the lateral diffusion *D*_*x,y*_ and the axial diffusion *D*_*z*_ from two-dimensional and one-dimensional MSD curves, respectively (**Fig. 3c, f, i**).
ii. For the cell edge, we first parameterized the contour of the membrane by a one- or two-dimensional polynomial. Diffusion parallel to the cell edge (x’ coordinate, *D*_∥_) and axial diffusion (z coordinate, *D*_*z*_) were analyzed using one-dimensional MSD fits (**Fig. 3d, g, j**).
iii. For the analysis of TCRs on the microvilli, we parametrized the shape of the microvillus by a one-dimensional polynomial (x’ and y’ coordinates). Diffusion parallel to the microvillus (x’ coordinate, *D*_∥_) was obtained from one-dimensional MSD analysis. For diffusion along the circumference (y’z-plane, *D*_*o*_), first, the radius of the microvillus was estimated by determining the center of all localizations on the y’z-plane and calculating their mean distance to the center. To calculate arc distances L, we first projected all localizations onto the estimated microvillus circumference with radius r. The angle *θ* between the positions on the circle was calculated and used to determine the arc distance *L* (**Supplementary Fig. 6**):

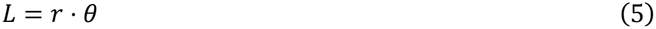

The diffusion coefficient was determined from the resulting one-dimensional MSD curve (**Fig. 3e, h, k**) of the arc distance *L*.

For activating conditions, we examined four regions of interest: i) the cell-bilayer interface, ii) the cell edge, and two populations within the cSMAC: iii) positions within 30 nm distance from of the bilayer (z < 30 nm), and iv) positions above 30 nm (z > 30 nm). Analysis of the cell-bilayer interface and cell edge was performed identical to resting conditions (**Fig. 4c, d, g, h, k, l**). For the diffusion analysis of TCRs within the cSMAC we determined the lateral diffusion *D*_*x,y*_ and the axial diffusion *D*_*z*_ from two-dimensional and one-dimensional MSD curves, using the same approach as for the cell-bilayer interface (**Fig. 4e, f, I, j, m, n**).

### Simulations

To quantify the potential bias in the estimated axial positions due to psf smearing during the illumination, we performed Monte-Carlo simulations. We generated realistic synthetic single-molecule localization microscopy (SMLM) image stacks of molecules at an axial position of z = 0, 100 and 200 nm while varying the diffusion constant *D* and the illumination time *t*_*ill*_ . The simulations incorporate background signal, photon shot noise, and camera characteristics.

For each emitting molecule, the psf *h* is evaluated at its axial position and shifted and interpolated onto the camera pixel grid according to its lateral coordinates. The resulting psf is scaled by the prescribed signal level *N*. For a single emitting molecule, the expected intensity at pixel (*i*) is

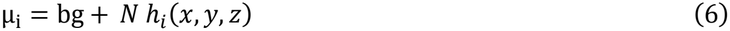

where *bg* denotes the spatially uniform background level and *h*_*i*_(*x, y, z*) denotes the psf sampled on the camera grid for a molecule at position (*x, y, z*). Smearing was modelled by simulating 20 sub-steps per illumination time. Each sub-image was simulated with a signal level of *N*/20 and the resulting sub-images were summed up.

Photon shot noise is introduced by drawing Poisson-distributed random values with means given by the expected pixel intensities. Camera quantum efficiency and gain are included in the conversion from photon counts to digital counts. Gaussian noise is added before conversion to digital counts to represent sensor readout noise. Finally, a camera baseline offset is added to avoid negative pixel values, and the images are converted to 16-bit unsigned integers.

Simulated images were localized using the same analysis as for experimental data. Resulting z-positions were compared to ground truth positions to quantify the smearing-induced bias (**Supplementary Fig. 6**).

## Data availability

The data generated in this study, including code to produce the figures have been deposited in the TU Wien Research Data database at *[link will be provided upon acceptance of the manuscript]*.

## Acknowledgements

This research was supported by the Austrian Science Fund (FWF) (Projects numbers 10.55776/P32105, 10.55776/PAT4578024, 10.55776/P36022). For open access purposes, the author has applied a CC BY public copyright license to any author-accepted manuscript version arising from this submission. The authors acknowledge the cell culture core facility (CCCF, TU Wien) for providing lab infrastructure and equipment. Financial support to JBH was provided by the German Cancer Consortium (DKTK) Berlin and the Innovative Medicine Initiative T2EVOLVE, “Accelerating development and improving access to CAR and TCR-engineered T cell therapy”.

We thank Anezka Majkova, Caroline Kopittke and Neetu Rajendran for their work on mouse T-cell preparation, and Lukas Schrangl for assistance with data analysis and programming.

## Author Contributions

**Anna Gaugutz:** Conceptualization, Methodology, Software, Validation, Formal analysis, Investigation, Writing – Original Draft, Writing - Review & Editing, Visualization. **Lukas Velas:** Conceptualization, Methodology, Writing - Review & Editing. **Elena Georgiou:** Methodology, Writing - Review & Editing. **Julian Maloberti:** Software, Writing – Original Draft, Writing - Review & Editing. **Simon Moser:** Software. **Alexander Jesacher:** Methodology, Resources, Writing - Review & Editing, Resources. **Marina Bishara:** Investigation. **Johannes Huppa:** Resources, Writing - Review & Editing. **Stefan Howorka:** Conceptualization, Methodology, Resources, Writing - original draft, Writing - review and editing, Supervision, Funding acquisition. **Gerhard J. Schütz:** Conceptualization, Methodology, Resources, Writing - original draft, Writing - review and editing, Supervision, Funding acquisition.

