## Supporting Information for "Three-dimensional single-molecule tracking in living cells with isotropic precision of 15 nm"

*e-mail: s.howorka@ucl.ac.uk; schuetz@iap.tuwien.ac.at

### Table of Contents



- Supplementary Figures ... 3
  - Supplementary Figure 1 ... 3
  - Supplementary Figure 2 ... 4
  - Supplementary Figure 3 ... 5
  - Supplementary Figure 4 ... 6
  - Supplementary Figure 5 ... 7
  - Supplementary Figure 6 ... 8
  - Supplementary Figure 7 ... 9
  - Supplementary Figure 8 ... 10
  - Supplementary Figure 9 ... 11
- Supplementary Tables ... 12
  - Supplementary Table 1 ... 12
  - Supplementary Table 2 ... 15
  - Supplementary Table 3 ... 16
  - Supplementary Table 4 ... 17
  - Supplementary Table 5 ... 18
- References ... 19

### Supplementary Figures

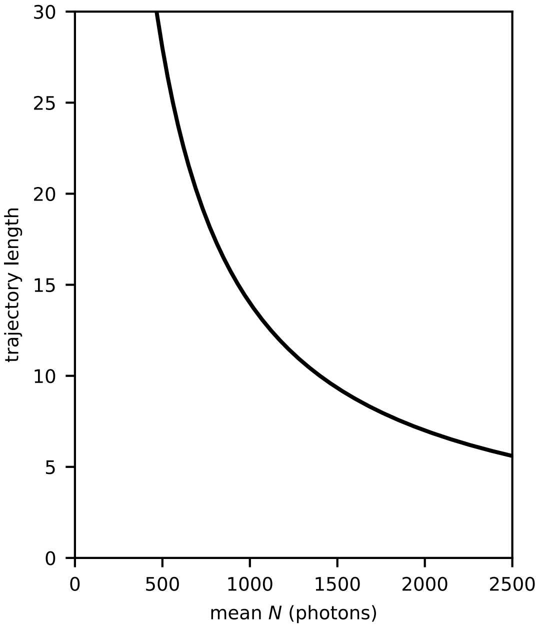


**Supplementary Figure 1: Mean single molecule trajectory length versus average signal N.** The mean trajectory length for Abberior StarRed is given by the ratio of the mean total photon count per trajectory until photobleaching, $\langle N_{red} \rangle = 14{,}402$ photons, and the signal per frame, $N$: $mean\ trajectory\ length = \frac{\langle N_{red} \rangle}{N}$

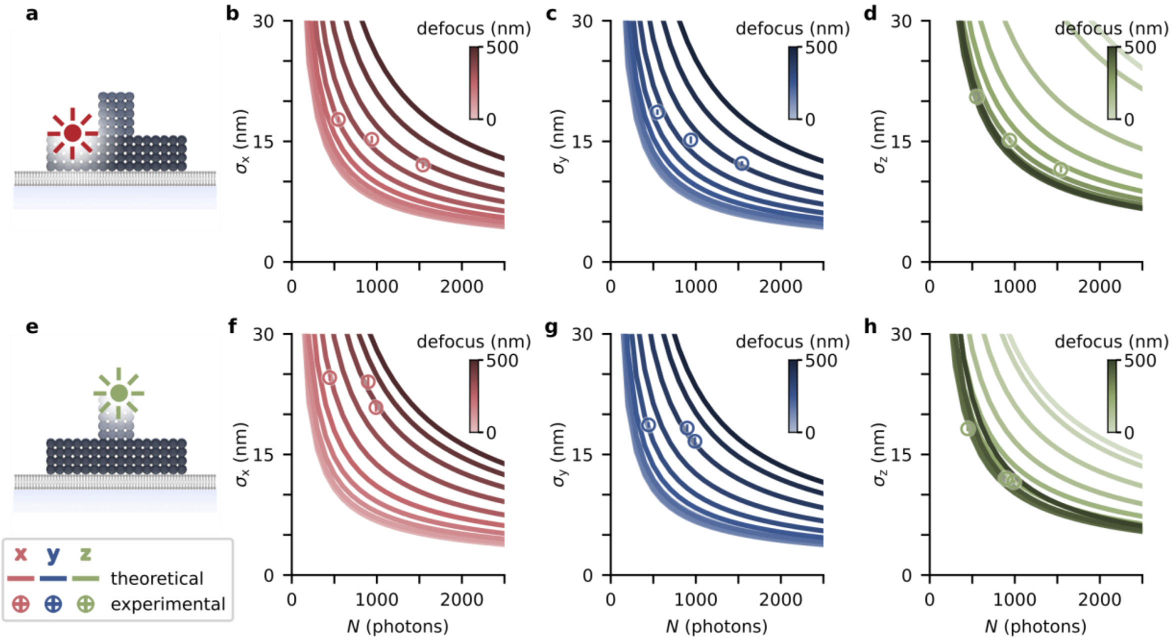


**Supplementary Figure 2: Theoretical and experimental localisation precision.** The theoretical localisation precision was calculated based on the CRLB considering supercritical angle fluorescence and aberrations of our microscopy system. Calculations were done for Abberior StarRed (**a-d**) and Cy3 (**e-h**) in x-direction (red curves; **b, f**), y-direction (blue curves; **c, d**) and z-direction (green curves; **d, h**) as function of the single molecule signal $N$ (in photons) and the defocus (color gradient). For the z-position and background we used mean values obtained from experimental data (Abberior StarRed: z = 18 nm, bg = 1.6 photons. Cy3: z = 22 nm, bg = 2.2 photons). We varied the defocus from 0 nm to 500 nm in 50 nm steps. Increasing the defocus leads to improved localisation precision in axial direction ($\sigma_z$) but comes at the cost of decreased localisation precision in x ($\sigma_x$) and y ($\sigma_y$). The experimental localisation precision was determined from single-molecule experiments of fluorescently labelled DNA nanostructures on gel-phase SLBs (**a, e;** round data points) by calculating the standard deviation of the obtained positions within single trajectories and averaging these values over multiple trajectories ($\sigma_{x,y,z} = \langle std(x, y, z) \rangle$). The mean signal $N$ was varied by changing the excitation laser power: for Abberior StarRed we used a laser power of 0.27, 0.50 or 0.95 $kW/cm^2$; for Cy3 we used a laser power of 0.85, 1.71 or 2.14 $kW/cm^2$.

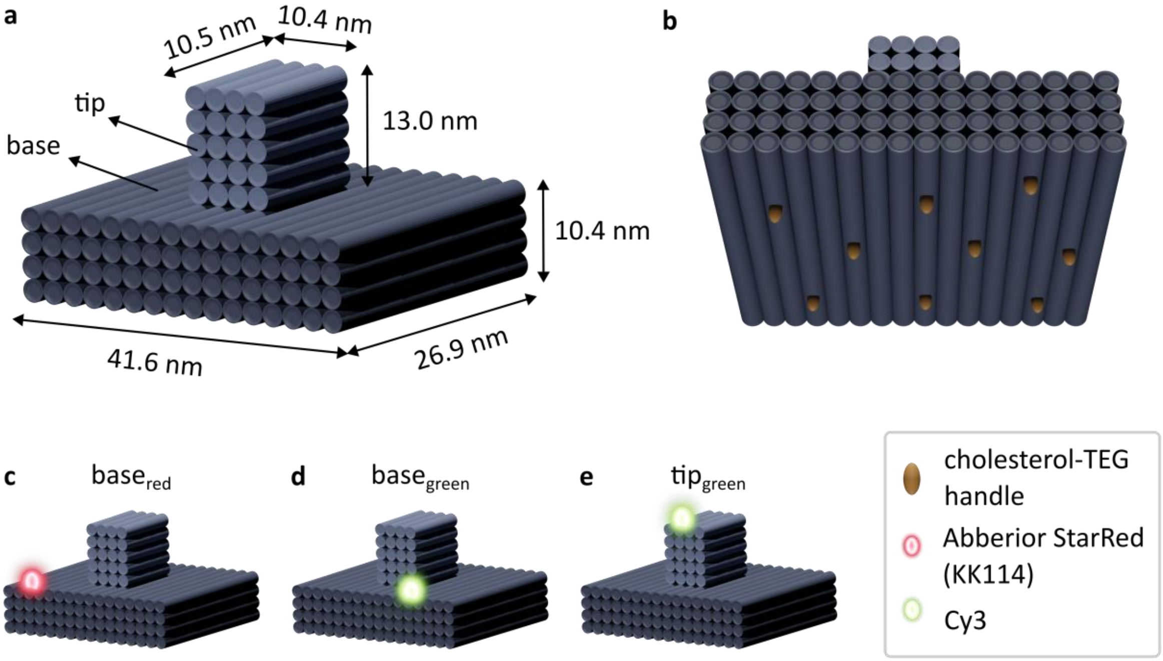


**Supplementary Figure 3: Design and dimensions and DNA nanostructures.** Nanostructures were adapted from a previously published DNA structure[1]. In short, the nanostructures with base and tip (**a**) are made of DNA duplexes (grey cylinders). Predicted length, width and height of the base are 26.9 nm, 41.6 nm, 10.4 nm. The length, width and height were determined experimentally to be 32.1 ± 0.5 nm, 41.2 ± 0.5 nm and 14.5 ± 0.6 nm using transmission electron microscopy (TEM)[1]. Dimension of the tip were predicted to be 10.5 nm in length, 10.4 nm in width and 13.0 nm in height, matching experimentally determined values of 9.9 ± 0.5 nm, 10.8 ± 1.1 nm and 13.0 ± 1.0 nm. The nanostructures have nine cholesterol-tetraethylenglycol (TEG) anchoring sites for SLB attachment (**b**). Three constructs were made for single molecule experiments by labelling the nanostructure at specific positions either with Abberior StarRed (KK114) on the base (“$base_{red}$”, **c**), Cy3 on the base (“$base_{green}$”, **d**) or Cy3 on the tip (“$tip_{green}$”, **e**).

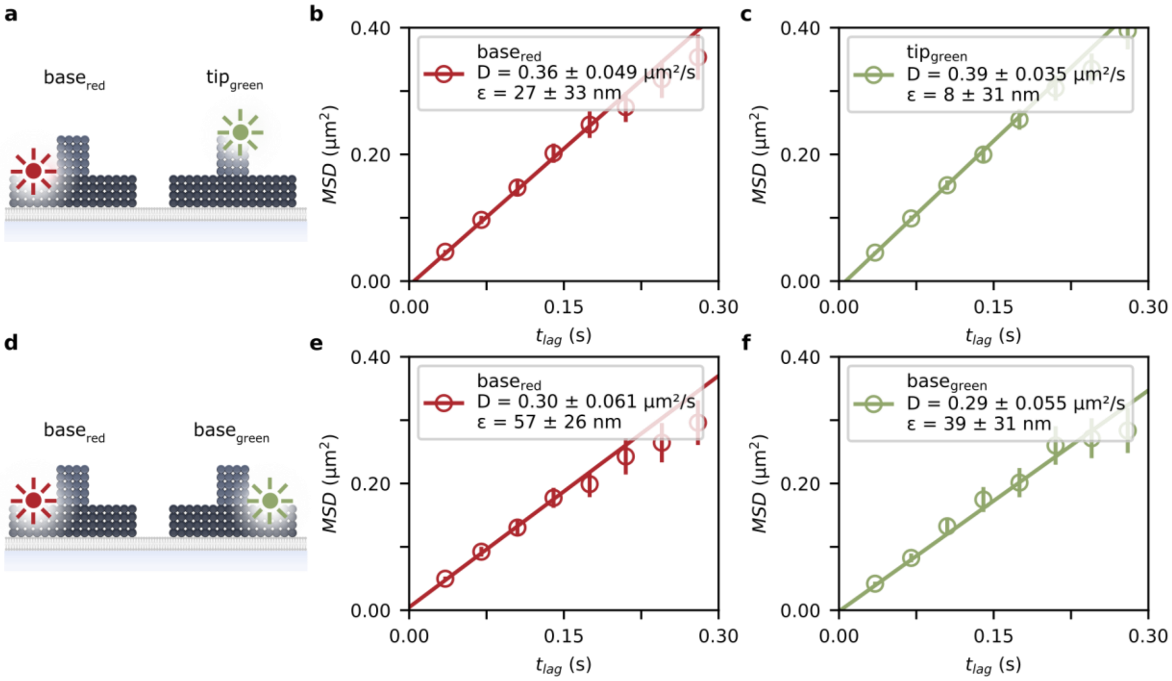


**Supplementary Figure 4: Mobility of DNA nanostructures on fluid-phase SLBs.** Diffusion constants were determined by single-molecule tracking experiments of DNA nanostructures $base_{red}$ and $tip_{green}$ (**a-c**) and $base_{red}$ and $base_{green}$ (**d-f**); each combination was recorded on the same SLB. The mean squared displacement, $MSD$, was plotted as function of the time lag, $t_{lag}$, for the lateral movement (**b, c, e, f**). The diffusion constant D and positional accuracy ε were determined by fitting the first two datapoints assuming free Brownian motion: $MSD = 4D(t_{lag} - \frac{1}{3}t_{ill}) + 4\epsilon^2$.

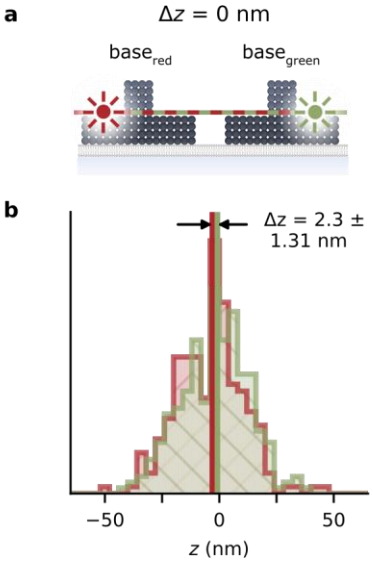


**Supplementary Figure 5: Experiment for aligning the red and green color channels.** DNA nanostructures $base_{red}$ and $base_{green}$ were anchored to the same fluid-phase SLB (**a**). We analysed the histograms of the z-positions (normalized histograms; $N_{red} = 242, N_{green} = 282$ localisations) and compared the medians (full lines) to determine the offset between the green and red color channel, yielding $\Delta z = 2.3 \pm 1.3\ nm$ (**b**).

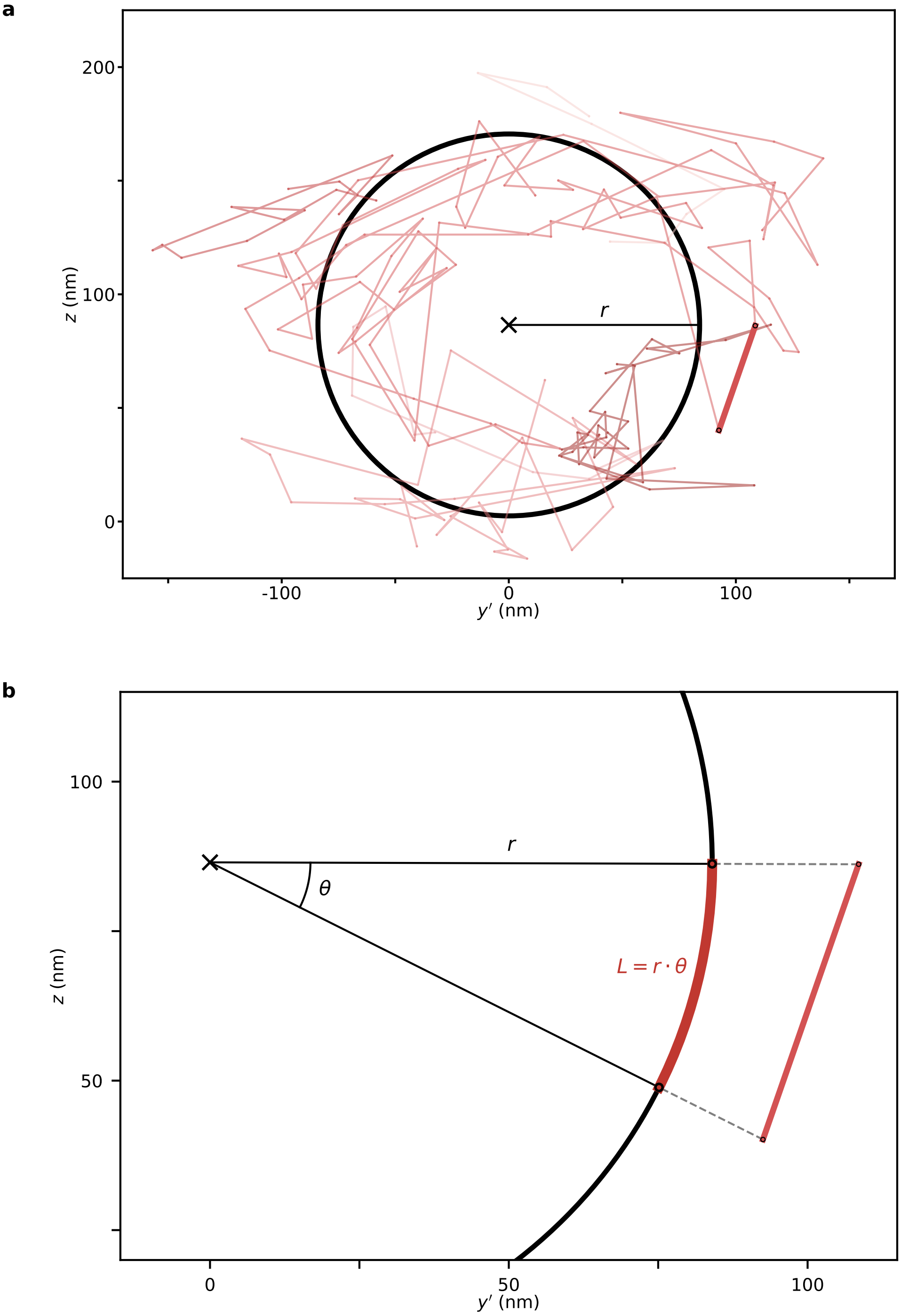



**Supplementary Figure 6**: **Microvillus circumference gets approximated by a circle and arc distances are calculated. a)** We estimated the microvillus radius by determining the centre of all localizations on the y’z-plane (black x) and calculated their mean distance to the centre. For the data shown here, we determined a radius of $r = 84\,nm$. **b)** To calculate arc distances L, we first projected all localisations onto the estimated microvillus circumference with radius r. Here, one exemplary step of a trajectory highlighted in bold in **a)** is shown. The angle $\theta$ between the positions on the circle is calculated and is used to determine the arc distance L:

$$L = r \cdot \theta$$

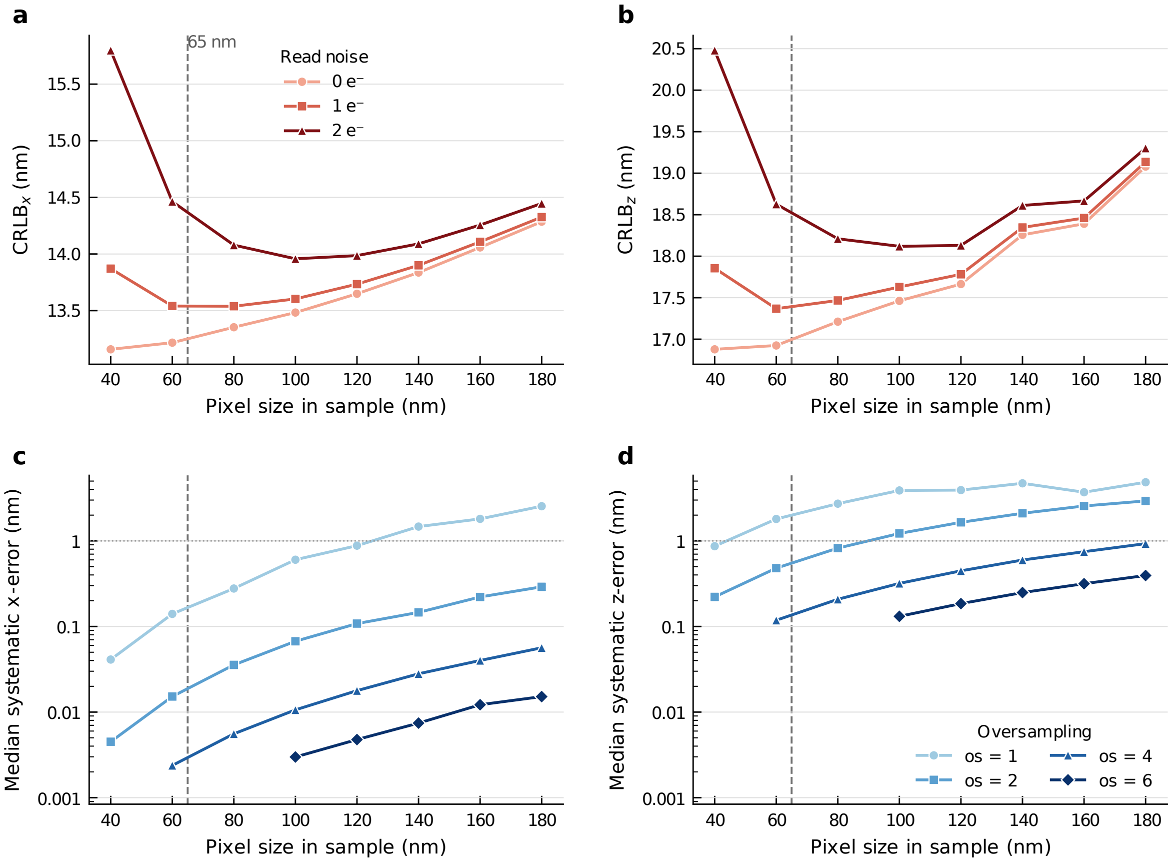


**Supplementary Figure 7**: Effect of the pixel size on the localization precision. **a, b)** Cramér–Rao lower bounds (CRLB) of the lateral (a) and axial (b) molecule position, plotted against the effective camera pixel size. Each curve is for one camera read noise value: 0, 1 or 2 $e^-$ rms. The CRLB is averaged over the z-range $z = 0–200$ nm. **c, d)** Largest systematic lateral (c) and systematic axial (d) errors from fitting noise-free images, for PSF models with oversampling factors os = 1, 2, 4, and 6. The median is taken over 25 lateral sub-pixel emitter positions per z-position. The “ground truth” images were computed with 16-fold oversampling. The fit model interpolates the os-fold oversampled PSF with cubic interpolation and integrates each camera pixel by point sampling. Missing points are oversampling factors for which the model pixel (pixel size/os) would be smaller than 15 nm. The horizontal dotted line marks 1 nm. The vertical dashed line marks our camera pixel size of 65 nm.Parameters: NA = 1.46, $\lambda = 670$ nm, refractive indices 1.33 (sample) and 1.52 (immersion and coverslip), defocus setting 450 nm; signal = 2000 photons, background = 50 photons per $(10\ \mu m)^2$ of camera area. Read noise is 1 $e^-$ in (c, d). The fitted molecule images measured about $2\ \mu m \times 2\ \mu m$ ($3\lambda$), rounded to a whole number of pixels.

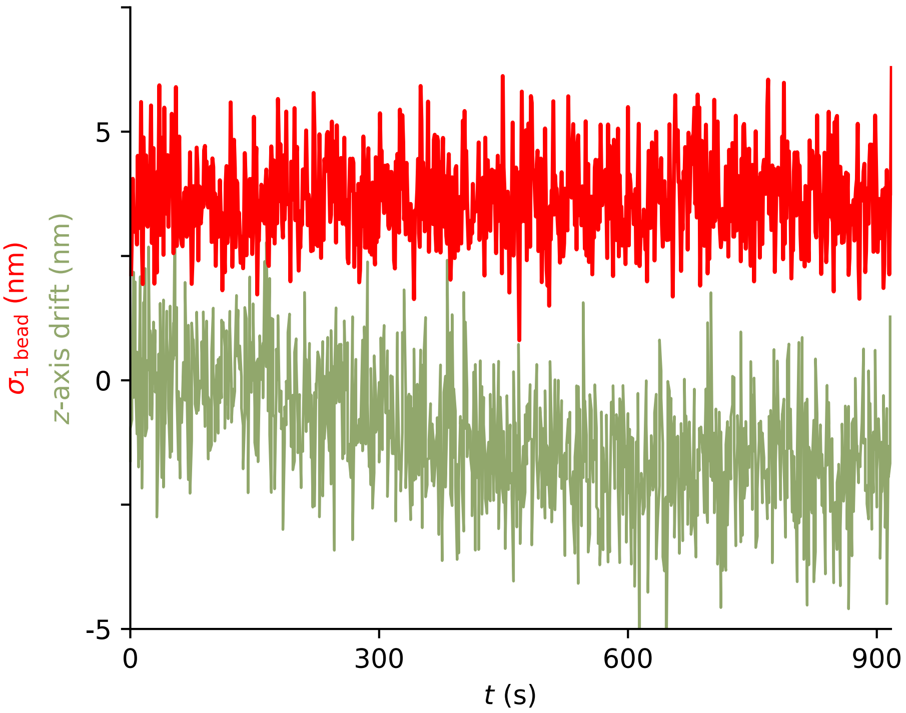


**Supplementary Figure 8: Axial drift of fluorescent microspheres.** $N = 10$ fluorescent microspheres were tracked over time at a frame rate of 1 frame per second in defocused mode ($\Gamma = 450\ nm$), with the focus hold system active throughout the measurement. We referenced each z-position to the microsphere z-position in the starting frame, calculated the average over the ten microspheres, and plotted its time-dependence (green). For calculating the sensitivity of the focus hold system, we used the variance of all averaged microsphere positions, $\sigma_{total}^2$, which includes contributions from fluctuations of the focus hold system, $\sigma_{focus-hold}^2$, and localization errors of the determined average z-position, $\sigma_{localization}^2 = \frac{\sigma_{1\ bead}^2}{N}$, where $\sigma_{1\ bead}^2$ refers to the z-localization precision of a single microsphere (red); $\sigma_{1\ bead}^2$ can be estimated from the variance over all microsphere positions per frame, averaged over all frames. Together, we obtained $\sigma_{focus-hold} = \sqrt{\sigma_{total}^2 - \sigma_{localization}^2} = 0.72nm$.

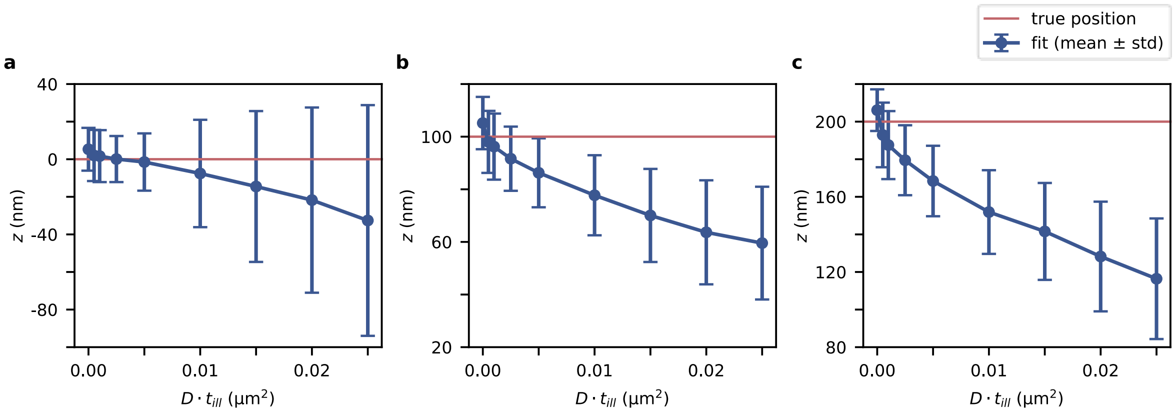


**Supplementary Figure 9: Monte Carlo Simulations to analyse the effect of PSF smearing during the illumination.** Single molecule signals were simulated at three axial positions: **a)** 0 nm, **b)** 100 nm, **c)** 200 nm with a defocus of 350 nm while varying the diffusion constant $D$ and the illumination time $t_{ill}$. Smearing was modelled by simulating 20 substeps and summing the resulting images. As expected, the z-position bias scales with the product $D \cdot t_{ill}$; it becomes negligible below $D \cdot t_{ill} = 0.001\ \mu m^2$.

### Supplementary Tables

**Supplementary Table 1: DNA staple strands used for assembling DNA nanostructures.** Staples strands annotated by an asterisk (*) are replaced with homologous strands that include the handle sequence (strands that have “chol” in their name) required for hybridizing cholesterol-modified DNA oligonucleotides. Staples strands annotated by two asterisks (**) are replaced with homologous strands that include handle sequences to hybridize a fluorophore-modified DNA oligonucleotide. Note, for each construct only one of these staple strands is replaced: For labelling with Abberior StarRed at the base “Plate-085-red” is used (nanostructure “$base_{red}$”); for labelling with Cy3 at the base “Plate-009-green” (nanostructure “$base_{green}$”) and at the tip “Tip-017-green” (nanostructure “$tip_{green}$”) is used. Handle sequences are in lower case letters.

| Name | Sequence (5´ → 3´) |
| --- | --- |
| Plate-001 | ATCGGATCCGGTATTCACTTGCGGCGAGGAAATTAAG |
| Plate-002 | TTGGAGAATAGCTACAGGTAGACGATAA |
| Plate-003 | TGATCCAGGCGGCTACGAAGAAAACGAA |
| Plate-004 | TGAAATCTAAAGAGAATAGAAAAAAAAG |
| Plate-005 | GGCTATCGGTTTATCAGCTTACGTTGAAGTAACACTCATAGTTA |
| Plate-006 | TTTAATCAATAGCCTATTTCCGTATAAAACTAAAACACGAGGCG |
| Plate-007 | TCCTCATATATTTATAAATAAGGCGTTAATGTTTAGTCGAGAA |
| Plate-008 | CCCTACCAGAGCCAAATCAAACCAGGCG |
| Plate-009** | GCTGCTTTCCAGTTTAAATTTAACGCCAT |
| Plate-010 | CATCGCCCTCTTAAACAGCTTGATCGTGGGAACAAGGGGG |
| Plate-011 | AAGTCCTGTTAGAGCCCCAGTAGCATGG |
| Plate-012 | AAATTAACCGTTGCTGATTGCAAGCGGTTACCAGACGAAAGATT |
| Plate-013 | GAAAGATTTTAAAACGAACT |
| Plate-014 | CGCTTTTGAATTGAAACAAACATCAAGACTGATTGCAGAACGTA |
| Plate-015 | TTTTGGAAGCTCAGTAATAAGTATTTTCCATT |
| Plate-016 | CGAAACGCTAAAATATCTTTAGGAAACA |
| Plate-017 | CTTGATCCTTATCATTCATCGAGATCTTCACA |
| Plate-018 | ACCGCACTCCAAGAACACCAGCGCGGAA |
| Plate-019 | AGGTGGTGAATTACGCATAACCGATATAAAAGACAGAATTGTAT |
| Plate-020 | GCGGATAAGAAACGATGAGAGAATCGCTAATATCAGAGAGTAAA |
| Plate-021 | AGGTGAGGCGGTCAGTAACCTCAAATGG |
| Plate-022 | GCTCATACAGAGGAATTGCGTTGCGCTCATAAG |
| Plate-023 | ATTAGAAAGCGCTAAATCCTAGGGAACCACTTTGAA |
| Plate-024 | CTATTACGAGATGGGCAACCCGTCGGATTCTCACCGATAGTTGAGCCA |
| Plate-025 | TACCAGTATTACGCCCTTTTACACAATAACGGATTCGCAAA |
| Plate-026 | CAATCATTTTGCGGAACAAAAGAC |
| Plate-027 | GCTTGACGGGGAAAAGCACTAGCCGCCAGACATCTT |
| Plate-028 | GTCACCCTCAGCAGCGTTCGGTCGCCATCCCC |
| Plate-029 | AGCAACAAAAAGCCTGTTCGTAATCATGGTCATGCCAAGC |
| Plate-030 | GCACCTGCTTTAAACATGAGGAAGAGCC |
| Plate-031 | CATTGAAACCACATTGAGGACCCTCAATCAATATCTGAT |
| Plate-032 | CATTAAAAATACCGAAAATGGCTAGTTT |
| Plate-033* | TTTCGAGCATGCGCCGGAGGCATTTAATAAGAGAATATAACAAT |
| Plate-034 | ACCTCCCGTAAGAACGAGAACTGGAAGAAACGGGGT |
| Plate-035 | GGATTATAATTTTTTCGCTTTCGACGAC |
| Plate-036 | AGCAAAGAAGTGTTTTACTT |
| Plate-037 | AGGAAGGGAACCAAATCAGGGC |
| Plate-038 | CAACGCTCAACAGTAGGGCTTTAGGCACTAGACAG |
| Plate-039* | GAGGACCCAGTAAGCAGGTCAGTTAAAATTAT |
| Plate-040 | GCTGTCCCTTATACGGTACGCTT |
| Plate-041 | AAGTTCACCGGATATTAGCGAATAAGGCTTGCCCTGACGAGAAATCAT |
| Plate-042 | CATAGGCTGATACATAGGTCAGACGAT |
| Plate-043* | GGTCACGAACGTGGATCATATGCGTTATACAAATTCTTAAAT |
| Plate-044 | ATTCTTACCAAAACAACAG |
| Plate-045 | CAAGGCGATTAAGTTGCGAGTAACGCATCGTA |
| Plate-046 | CAAAAGGTTATCCTGTAGCAAACCAGGCAAGAT |
| Plate-047 | CGGGATACCAAGATCCGCGACCTGCTCCTACGAGGCTGTGCCTT |
| Plate-048 | CTAATGCAGGCTGACCAGCCACCAGAACCGCCCGC |
| Plate-049 | CGGACACCGTACTCAGGAGGCAGAACCGCTGA |
| Plate-050 | TTCAGGCTGCGCAACTTTTGAG |
| Plate-051 | CTGAAATAAGTTAGAGGCTGGAATCGTCTGATTGTA |
| Plate-052 | GCGTAACGTTTTCTGTGCTAAACAACTTTCAA |
| Plate-053 | GCGTATGAGACGGTTGAGAAG |
| Plate-054 | AATCAGATCATTACCGTAAG |
| Plate-055 | GTAAAACGACGGCCAGTAGCTGTT |
| Plate-056 | TACCCACCACCGCCCTCAGAGCCGCCACTTGAGGCAACGGACCA |
| Plate-057 | GAGGCAGAACCAGTGTACAGCGTAACAA |
| Plate-058 | AGTAAGTATGTTGAAAATACTGAGCTAAAAGG |

| | |
| --- | --- |
| Plate-059 | CCACCTATTTTGCAATTTTATCCTGAATATCAGATGATAT |
| Plate-060 | TAAAATCGGCCAACGCGCTCCT |
| Plate-061 | TGCGAACAGCCCTGAGTTTCGTCACCAGTCTGC |
| Plate-062 | ACCTTTTTTCAAAATCACGC |
| Plate-063 | TCAAGTTAGAATCAAGTGTAACGT |
| Plate-064 | GTACTGGTGTAGAAGAAAAA |
| Plate-065 | CACGCCTCAGGAAAGCGCCATTC |
| Plate-066 | GCAATTTTCATCGTAGGAATATAGAAGGACAT |
| Plate-067 | CAAAAGGCAGATTTACCTACAAAGTATTATTAA |
| Plate-068 | TCCTGTGTATACGAGCCCAATAGGTTGTTAAATCA |
| Plate-069 | AGAGGCGGCAACAGGAACT |
| Plate-070 | ATTACCTGCGCAGAGGTTCTGACCTGAAAGCGCTGCCCGCATTA |
| Plate-071 | TAACAAGCATCACCTTGCTGATTAACACTATAGCTA |
| Plate-072 | GGGAAACACCCTGAACAAAGGTGCCGGATTCCACAGATAGACCG |
| Plate-073 | TTTTAGCGTCTTTCCAGAGCCCCAATCCGGCGCAAG |
| Plate-074 | CATCAGTTAAATCTACTCCACTATGGACTCCAGC |
| Plate-075 | GCTTACCCCGATTAAAGC |
| Plate-076 | GATTGTCAGTGCGTTCCAGT |
| Plate-077 | GGGACGACGACAGTATCGGTTGGTGTCCAGCTGGATGTGCTG |
| Plate-078 | GGCCTTGCTGGTTTCACCAGTTGGGCGCAATGTTTAGTTAATAT |
| Plate-079 | AAATCAGAGCCCATGTACCAATCTCCAAAGGAACAACTAAAGGAAT |
| Plate-080 | ATAACATTGAGGGAGGTTTGGGAAAACA |
| Plate-081 | AACGCCAAGTTACAAAATCGAGCAAAAGAAGGGACAAGCCATTGTTT |
| Plate-082 | TATCACCAGAAACCCTAAAGGGGTCAT |
| Plate-083 | CCTTTACATTTTTGTTCCCAATAAAAACAATGTAG |
| Plate-084 | GAGGGTGAAAGGACAGAAGGACATCATATTCCTG |
| Plate-085** | GAACCACCACCCTTTAATTGTTGCAGGGA |
| Plate-086 | ATTCATTGAGCCAGAAGGTAACTTAAACA |
| Plate-087 | ATGGGCACCGCTTCTGTCA |
| Plate-088 | ACCGTAACCACCGAGCACGTATAACGTGCCAGAATCTATTATAT |
| Plate-089* | TTATTCATCAATATAATCCTACCTA |
| Plate-090 | GCAGCCCTTCACAGGCTTTTTTTTGCCA |
| Plate-091 | TGGGTCAACAATAGATTAAGACGCGATTAGTATTGC |
| Plate-092 | GAGAAAACTGATGCAAGGGATTTTACCGAGTAAGTT |
| Plate-093 | GAGTAGTTGGGAAGAAGAGATTTA |
| Plate-094 | AGTAACAGTGCCGGAACCTAAAAAACCT |
| Plate-095 | ATTAGTTGCAGCAGAAGATAAAAAGT |
| Plate-096 | AAAAAGCCATAAGAATGGCGCTGGCAGAGCGGCAGT |
| Plate-097 | ATAGGGAGATACATAATTTACATTTTATTTTA |
| Plate-098 | CACCCCAAAATTATTTATTTTCAGTTAGTCTT |
| Plate-099* | GTAGCAATTATAATCAGCTTAGGTAACTATATGTAAATGCTTTT |
| Plate-100 | CCACGCCTGCAACAGTGCCACGACGTT |
| Plate-101 | AGGAAAATCAAAAACAAGAGGTTAATAAGAACTGGC |
| Plate-102 | CCTCTTATTCTGGGGGTTTTATGGATTAAGGTGGCACTTGAGAA |
| Plate-103 | CATGATTTTGACGACATTCAATTAG |
| Plate-104 | CGCGACCGTGTGTAGTTAATTTCATCTTCGCCTGTTCTGAATCA |
| Plate-105 | TTATTTATCTAATTTGAGCC |
| Plate-106 | ATCAATAATAATTTACTATCACCGAACGTCACACAG |
| Plate-107 | GGAATACCAGCAACACTATCATAAGATAAATTTTTTGATGATACAACA |
| Plate-108 | TTGCATGCACAAACTACAAACGGCTAATGGGATAGGT |
| Plate-109 | AAACAGGCCGGATCACCGACCAAACAAAAGTC |
| Plate-110 | TAATGCGCCACACAACGAAATTGTCTGGCCTTGCTTTCAT |
| Plate-111 | AGTGAATAACAGTACATTACCGCCTTCTGGCCCCA |
| Plate-112 | CAAACTCTGTAAAGTCAATAGTGAATTTAAACCTCCGGTGAGGCCAGAC |
| Plate-113 | GGGTTAGAGATTGTTTAAAATCTAAACTAATACCTCTTCG |
| Plate-114 | CTTTCGCAATAAGCCACCCTTTTAGTACGCGGGATCAAACGGGT |
| Plate-115 | GCAAATATCATCGCCTCCCTCGTTCCAC |
| Plate-116 | TCATTATAGGTTTAATGGGGTCGAGGTGCCGTAAGCCGGCGCTG |
| Plate-117 | GTAGCCAGGGCGCGTACATTAGCAAACA |
| Plate-118 | CTTTTGAGAAGATCGTCGCTATTAATTACAATTTCACATG |
| Plate-119 | GCCGTATTACATTTAAATTTTCCCCCGATCAC |
| Plate-120 | TAGTAAATTGGGCTTGAGATCCAGTCAGCCCAACGT |
| Plate-121 | TGACACACCCGCTCCCTCAGAAATCGGACGAG |
| Plate-122 | TGTTAAATAATATCCCATCCTCGGCTGTATAT |
| Plate-123 | TAAGAAAATCAACAGTTAATTGAGAACATAAAAACAGGGAAGCG |
| Plate-124 | GAATTTTACAAACAATTCGACAACGTTTGAGTGCAC |
| Plate-125 | GATTGTTGACCATTACCTATGGTTAATGCCAG |
| Plate-126 | CAAGAGCTCACATTCTTTGAGGCGAGGGTAGCAACGGCTTTT |
| Plate-127 | TTGCGTAGGCACGTAAAACATCGC |
| Plate-128 | TTAACGGAAGCATAAAGTGTTATTTTTGCGAA |
| Plate-129 | TTTTTAATGGAAACCTTGCTTATC |
| Plate-130 | CGCACTCCAGCCAGCTTTCCGGATTTT |
| Plate-131 | CCTGTCGCCGACAATGACAACAAC |
| Plate-132 | AGCCGCGCTAACGGAAGCCTTAAATCAAGTAAC |
| Plate-133 | AGAACAGCTAATGCAGAACGCTGACCTAGCTT |
| Plate-134 | CAAAAGTTTTTTTTCAACTTTAATCATT |
| Plate-135 | GAACTCCAAAAGGAATATGTTACTAATTTACCCTTG |
| Plate-136 | AAGCGTCAGAAAATCCATAGTAAGACATTCAA |
| Plate-137 | TTCGATTAATGGTTTGACCAGTATTAGA |
| Plate-138 | TTTTAAAATCGTATTACATTTGAGGATTTAGA |
| Plate-139 | TGGTACCCTCAGTTCATCAAGACAAGAACCGGA |

| | |
| --- | --- |
| Plate-140 | GAAACACCAGTCACACGACCCGTG |
| Plate-141 | ACATGTAATTAATTGAGCGTTTTCATCGGCATAGCC |
| Plate-142 | TAAAGTCAGAACCGCCTCCGAAATCGGCAAAAGTTT |
| Plate-143 | GACGACGAAGTACCGACGTAATCAAATC |
| Plate-144 | ATAACATGATTAAGACTCCTAAGGAAACGAGG |
| Plate-145 | GCCAAGTATTAGACTAACTG |
| Plate-146 | ATGATTGTAAACGACTGGATAGCGTCCAACGGAGATGCAGGAGT |
| Plate-147* | AATAAGTAATAAAAGATGATACCT |
| Plate-148* | TGACCAAAGACAAAAGGGCGCTCAATCGACAA |
| Plate-149* | AATCTAGCGATAGCTTAGAT |
| Plate-150* | GCACTTTGAATATCAGATGAATATACAG |
| Plate-151 | TCTGTAGCCGGAACTCATCTTTGACCCCTCCC |
| Plate-152 | AAACACAGTAAGCAAATATT |
| Plate-153 | TCTAGGGTACCGAGCTCGAAGGGTGCCTCATCGGAA |
| Plate-154 | GCCCCAGCAGGCTACATGGCGTGTCGAA |
| Tip-001 | AGTAATTTTGAGAAAGGCTATCCTGAGAG |
| Tip-002 | TTAAGCAAGAGCATAACCAAAAACCAAAAGGGCTG |
| Tip-003 | CAGTCAAATGATAAATGAGAGGGTAAAAGAGA |
| Tip-004 | TGGCATCATATAATGCTTAAATATGCAAATAC |
| Tip-005 | AAAGTACGTTCCATATGACCGGAA |
| Tip-006 | TAAAGCCCAATGGTCAATACAAGG |
| Tip-007 | ATTATAATTCGAGCGAACCAATTCAACCGTTCTAGCTCACCATCAA |
| Tip-008 | ACAGGACCGAGAAGCCGATAAAAACCTCATAT |
| Tip-009 | CGCGAAACCGTAAAACAGCC |
| Tip-010 | CAGGTGCAAAGCGGATGGCTTAGAGCTAGAAC |
| Tip-011 | ACTTCTATTGTGTAGGCTTTAATTGCTCCTTTCAGG |
| Tip-012 | TTGCGGATTGCATCAAAGAG |
| Tip-013 | TATGATAACAGTTGATTCCTCA |
| Tip-014 | GAAGACCATAAATCAACCCGAAAG |
| Tip-015 | ACGGTAATAAAGTACAATACTGCGAGACGGGG |
| Tip-016 | CCAAAGCAAATATCGCGTTTGAGAGTACTAAAGATTATTA |
| Tip-017** | TGACTTTTGCGGTGTTTAGCAATAGTAGTAGCATTA |
| Tip-018 | CTGACTATCTTTTTCAGTTCAGAAGGATTAGCAAA |
| Tip-019 | ATTAAACGAGAAATAAATATATCAGAAATAGCATGTCAATCATA |
| Tip-020 | ACTAAAGATATAGTCAGAACATTG |
| Tip-021 | TTTTTTAATTGCTGAAATTCTACTTATATTTTCATTTGGGTTAGATAC |
| Tip-022 | CCTGTACTATTTCGCAAATTCTGCGAACGAGT |
| Tip-023 | GAAGAAATCAGGGGTTGATATCATTGAACAGC |
| Plate-033-chol | TTTCGAGCATGCGCCGGAGGCATTTAATAAGAGAATATAACAATtttcatcttcacactact |
| Plate-039-chol | GAGGACCCAGTAAGCAGGTCAGTTAAAATTATtttcatcttcacactact |
| Plate-043-chol | GGTCACGAACGTGGATCATATGCGTTATACAAATTCTTAAATtttcatcttcacactact |
| Plate-089-chol | TTATTCATCAATATAATCCTACCTAtttcatcttcacactact |
| Plate-099-chol | GTAGCAATTATAATCAGCTTAGGTAACTATATGTAAATGCTTTTtttcatcttcacactact |
| Plate-147-chol | AATAAGTAATAAAAGATGATACCTtttcatcttcacactact |
| Plate-148-chol | TGACCAAAGACAAAAGGGCGCTCAATCGACAAtttcatcttcacactact |
| Plate-149-chol | AATCTAGCGATAGCTTAGATtttcatcttcacactact |
| Plate-150-chol | GCACTTTGAATATCAGATGAATATACAGtttcatcttcacactact |
| Plate-085-red | GAACCACCACCCTTTAATTGTTGCAGGGAtttttttttttttttttttt |
| Plate-009-green | GCTGCTTTCCAGTTTAAATTTAACGCCATtttagctcactcagtctca |
| Tip-017-green | TGACTTTTGCGGTGTTTAGCAATAGTAGTAGCATTAtttagctcactcagtctca |

**Supplementary Table 2: Chemically modified DNA strands.** The DNA oligonucleotide modified with cholesterol-TEG at the 5’ end was used to enable lipid-anchor mediated binding to SLBs. Oligonucleotides modified with the fluorophores Abberior StarRed and Cy3 at the 3’ end were used to label nanostructures at defined positions, yielding structures $\text{base}_{\text{red}}$, $\text{base}_{\text{green}}$ and $\text{tip}_{\text{green}}$.

| Name | Sequence (5´ → 3´) |
| --- | --- |
| 5'-cholesterol | cholesterol-TEG-agtagtgtgaagatg |
| 3'-Abberior StarRed | aaaaaaaaaaaaaaaaaaaa-Abberior StarRed |
| 3'-Cy3 | tgagactgagtgagct-Cy3 |

**Supplementary Table 3: Annealing protocol for DNA nanostructure folding.** The annealing steps are listed with initial temperature ($T_i$) and final temperature ($T_f$) including the temperature gradient or dwell temperature for each step.

| Annealing step | $T_i$ (°C) | $T_f$ (°C) | Time step |
| --- | --- | --- | --- |
| **1** | 75 | 75 | 10 min |
| **2** | 65 | 25 | 1°C per hour |
| **3** | 25 | 10 | 1°C per 5 min |
| **4** | 4 | 4 | until collection |

**Supplementary Table 4: Imaging settings of experiments.** Overview of experimental settings (illumination time, delay time and laser power density) used for experiments, where data can be found in the figures listed in the column “Data in Figure”.

| Description | Data in Figure | Defocus (nm) | Illumination time (ms) | Delay time (ms) | 640 nm laser power ($kW/cm^2$) | 532 nm laser power ($kW/cm^2$) |
|---|---|---|---|---|---|---|
| Experiments to determine the localisaton precision in 3D | 2a; SI Fig. 2 | 350 | 5 | 5 | 0.27 | |
| | 2a; SI Fig. 2 | 350 | 5 | 5 | 0.50 | |
| | 2a; SI Fig. 2 | 350 | 5 | 5 | 0.95 | |
| | SI Fig. 2 | 350 | 5 | 5 | | 0.85 |
| | SI Fig. 2 | 350 | 5 | 5 | | 1.71 |
| | SI Fig. 2 | 350 | 5 | 5 | | 2.14 |
| Experiment for calibrating ISOTRACK | 2b; SI Fig. 4, 5 | 500 | 20 | 15 | 0.95 | 2.14 |
| T-cell experiments (negative control) | 3; SI Fig. 6 | 450 | 20 | 14 | | 2.14 |
| T-cell experiments (positive control) | 4 | 400 | 20 | 14 | | 2.14 |
| | 4 | 350 | 20 | 14 | | 2.14 |
| Axial drift experiment | SI Fig. 8 | 450 | 10 | 990 | | |

**Supplementary Table 5: Imaging settings of experiments.** Overview of analysis settings (parameter settings for prelocalisation, PSF defocus for localisation, tracking search range and gap size) used for experiments, where data can be found in the figures listed in the column “Data in Figure”.

| **Description** | **Data in Figure** | **Prelocalisation settings** | **Localisation defocus (nm)** | **Tracking** | |
| --- | --- | --- | --- | --- | --- |
| | | | | Search radius (nm) | Gap size |
| Experiments to determine the localisaton precision in 3D | 2a;<br>SI Fig. 2 | psf_radius = 15<br>search_radius = 6<br>signal_thresh = 5<br>mass_thresh = 150<br>N_crop = 35<br>min_dist = 23<br>dist_norm = math.inf | 350 | 455 | 2 |
| | SI Fig. 2 | psf_radius = 15<br>search_radius = 6<br>signal_thresh = 5<br>mass_thresh = 150<br>N_crop = 35<br>min_dist = 23<br>dist_norm = math.inf | 350 | 455 | 2 |
| Experiment for calibrating ISOTRACK | 2b;<br>SI Fig. 4;<br>SI Fig. 5 | psf_radius = 15<br>search_radius = 10<br>signal_thresh = 9<br>mass_thresh = 400<br>N_crop = 35<br>min_dist = 29<br>dist_norm = math.inf | 500 | 455 | 2 |
| T-cell experiments (negative control) | 3;<br>SI Fig. 6 | sigma_green = 0.1<br>min_dist_green = 15<br>thresh_min_green = 0<br>thresh_max_green = 28<br>thresh_rel_green = 20<br>N_crop = 35 | 450 | 325 | 1 |
| T-cell experiments (positive control) | 4 | sigma_green = 0.1<br>min_dist_green = 15<br>thresh_min_green = 0<br>thresh_max_green = 28<br>thresh_rel_green = 20<br>N_crop = 35 | 400 | 325 | 1 |
| | 4 | psf_radius = 15<br>search_radius = 7<br>signal_thresh = 10<br>mass_thresh = 400<br>N_crop = 35<br>min_dist = 24<br>dist_norm = math.inf | 350 | 325 | 1 |
| Axial drift experiment | SI Fig. 8 | psf_radius = 15<br>search_radius = 23<br>signal_thresh = 5<br>mass_thresh = 150<br>N_crop = 35<br>min_dist = 23<br>dist_norm = math.inf | 450 | 455 | 2 |
